# A modular wearable platform for simultaneous biochemical, biophotonic, and bioelectronic sensing

**DOI:** 10.64898/2026.12.08.772381

**Authors:** Thilina S. Ambagahawaththa, Munia Ferdoushi, Yasser Khan

## Abstract

Multimodal sensing is necessary for wearable health research, but designing dedicated electronics, hardware and software for each study repeatedly consumes researchers’ resources. One modular platform solves this problem. Here we report Mentaid v2, a wearable platform that combines biochemical, biophotonic and bioelectronic sensing for health applications. Its 40 mm by 40 mm battery-powered backplane integrates electrochemical, electrodermal and capacitive front ends with an iontophoresis driver, and two headers accept sensor cards, including optical sensors. The firmware publishes a JSON schema from which a mobile application builds dashboards without recompilation. All functions ran together on about 55 mW, and impedance magnitude agreed with an LCR meter to a median of 2.1%. Voltammetry tracked dopamine from 1 nM to 100 µM, and skin resistance and pulse rate from one participant followed a commercial device. Such a shared platform lets researchers put their resources into new sensors and studies instead of instrumentation.

## Introduction

Wearable sensors let researchers follow physiology outside the laboratory, during ordinary activity and over long periods ^1,2^. Biochemical sensing has extended this reach to molecular markers in sweat and other accessible fluids ^3^, and applications now run from passive mental-health monitoring to personalized disease management ^4–6^. Markers of stress, for example, include skin conductance, heart-rate variability and cortisol ^7^, so such applications need multimodal sensing that covers physiological and biochemical signals. Every body-worn instrument still trades measurement fidelity against size, power, comfort and operating time ^8–10^.

The trade is hard because each sensing principle asks something different of the electronics. Electrodermal activity (EDA) is a slowly varying skin resistance whose value depends on electrode placement and recording configuration ^11,12^. Bioimpedance needs an alternating excitation, and the result depends on frequency and on the electrode interface ^13,14^. Capacitive readout serves proximity sensing and, through microfluidic structures, sweat-rate measurement ^15–17^. Electrochemical biosensors need controlled potentials or currents and a matched readout ^3,18^. The electrode itself adds further constraints: wet, dry and insulating electrodes differ in impedance and motion artefact ^19^, skin contact impedance drifts with preparation and time ^20,21^, and both EDA and bioimpedance circuits must balance range, accuracy and power ^22,23^. A shared digital core therefore does not remove the need for a dedicated analog front end in each measurement domain.

Existing research platforms cover parts of this space. Empatica E3 and Shimmer combine EDA, photoplethysmography (PPG), temperature and motion with wireless streaming and local recording ^24,25^, and several flexible or open designs offer similar multimodal acquisition for physiological computing ^26–30^. Modular architectures such as M3BA, VersaSens, BioGAP and BioGAP-Ultra show that sensor boards can be exchanged on a common acquisition core, mostly for biopotential and optical signals ^31–35^. On the biochemical side, integrated sweat-sensor arrays, iontophoretic sweat extraction and combined chemical and haemodynamic monitoring have all been demonstrated ^36–39^, and wireless potentiostats now support several electrochemical techniques, in one case together with iontophoresis ^40–42^. Table 1 compares representative systems.

**Table 1.** Representative wearable research platforms, compared by the sensing electronics reported on the main acquisition board and on add-on modules, hardware reconfiguration, iontophoresis and local recording. Italic entries are sensing domains implemented on separate add-on boards. NR, not reported or not established for the cited configuration; it does not mean that a feature is absent.

| **Platform** | **Main-board sensing domains** | **Hardware reconfiguration** | **Ionto.** | **Local log** |
|---|---|---|---|---|
| Empatica E3<sup>24</sup> | EDA, PPG, temperature, motion | Integrated sensors | NR | Flash |
| EmotiBit<sup>29</sup> | EDA, PPG, temperature, motion | Sensor PCB on Feather host | NR | microSD<sup>*a*</sup> |
| M3BA<sup>31</sup> | EEG, fNIRS, motion | Modular EEG and NIRS architecture | NR | NR |
| VersaSens<sup>33</sup> | Motion (IMU)<br>*Add-on: EDA, ExG, PPG, temperature* | Interchangeable Heart, ExG, EDA and PPG modules | NR | NR |
| BioGAP-Ultra<sup>35</sup> | Motion (IMU)<br>*Add-on: EEG, EMG/ECG, PPG* | Stackable biopotential and PPG sensor boards | NR | NR<sup>*b*</sup> |
| Evert *et al.*<sup>39</sup> | Electrochemical, motion<br>*Add-on: optical (NIRS/PPG), temperature* | Modular electrochemical and optical as-semblies | NR | NR |
| Eprobe<sup>41</sup> | Multichannel electrochemical techniques | Integrated multichannel potentiostat | NR | NR |
| Biocoin<sup>42</sup> | Electrochemical, impedance, resistive sensing | Multiplexed external electrodes or sensor patches | Yes | NR |
| **Mentaid v2** | **EDA, electrochemical, capacitive**<br>*Add-on: PPG*<sup>*c*</sup> | **Two 15-contact sensor-card interfaces** | **Yes** | **NOR/SD** |

Main-board entries are measurement circuits on the primary acquisition board; italic *Add-on* entries need separate sensing-module electronics. Electrode pads, optical emitters and detectors, or external sensor elements do not by themselves imply a separate daughterboard. ExG, electrophysiological signals; fNIRS, functional near-infrared spectroscopy; IMU, inertial measurement unit. <sup>*a*</sup>EmotiBit recording is started from its host application and can continue after disconnection. <sup>*b*</sup>BioGAP-Ultra reports embedded flash, but autonomous raw-signal logging was not established by the cited description. <sup>*c*</sup>Mentaid v2 supports PPG through a MAXM86161 add-on and, separately, an external MAX30102 connected through the pin-expander interface, which was used in the concurrent-operation experiment (Supplementary Section S6) and in the recordings from the participant. Neither is a main-board PPG channel.

What these systems leave open is a reusable wearable core that holds the analog front ends for electrochemical, resistive and capacitive sensing next to a stimulation driver, lets new sensor electronics be added without redesigning power, storage and communication, and has been shown to run all of these functions at once. A second gap is on the phone: each new measurement normally requires changes to the companion application.

Here we present Mentaid v2, a 40 mm by 40 mm battery-powered backplane built to close both gaps. The board integrates an electrochemical front end for cyclic voltammetry (CV), square-wave voltammetry (SWV) and electrochemical impedance spectroscopy (EIS), an EDA front end, a capacitance-to-digital converter and a programmable iontophoresis current driver, with shared processing, storage and wireless and wired communication. Two 15-contact expansion headers carry analog, digital and power connections to application-specific sensor cards. The firmware publishes a JSON description of its streams and controls, and the mobile application builds its monitoring and control widgets from that description at run time. We characterize each front end against bench references, show that all functions execute together from a battery-side supply at about 55 mW, and demonstrate dopamine voltammetry and single-participant recordings of skin resistance and pulse.

## Results

### One 40 mm board carries four analog functions and accepts sensor cards

Mentaid v2 separates what changes between experiments from what does not (Fig. 1a). Processing, storage, power management and communication stay on the backplane, together with four analog functions that wearable studies need often. Anything else plugs in as a sensor card, so one core can serve chemical, optical and electrical measurements at the wrist and stream them to a phone. Figure 1d–f shows one recording of each kind from the experiments reported below. The assembled board occupies about the area of a smartwatch face (Supplementary Fig. S26).

**Figure 1.**
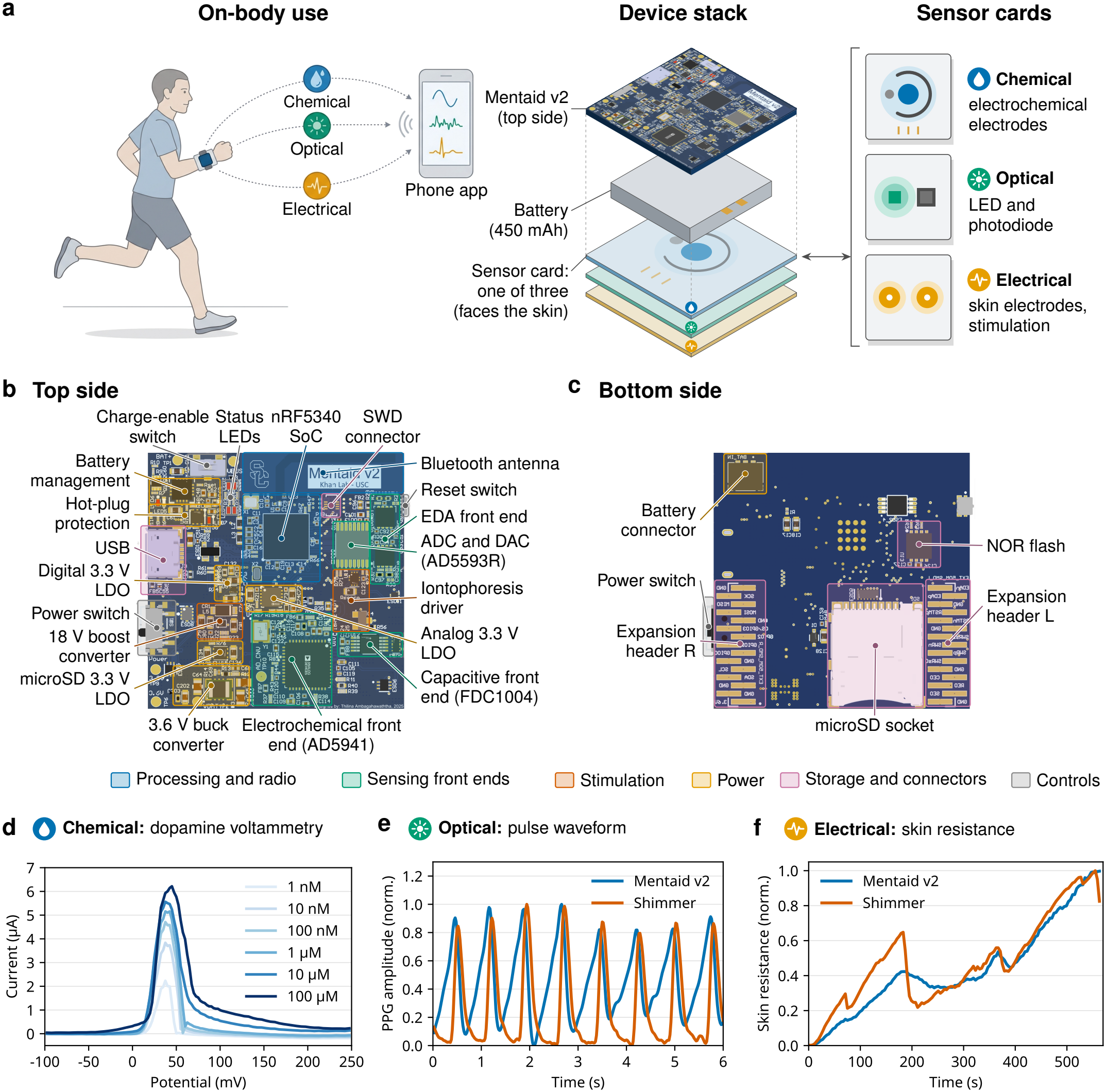
The Mentaid v2 wearable backplane. **a**, Concept. Worn on the wrist, the device collects chemical, optical and electrical signals and streams them to a phone application (left). The assembly is a stack (centre): the backplane on top, a 450 mA h battery under it, which is the largest capacity that fits these dimensions, and a sensor card on the side that faces the skin. The sensor card is one of three interchangeable types, fanned out at the bottom of the stack; the electrodes of the upper card are drawn as seen through it. On the right the three cards are drawn from their skin-facing side. **b, c**, Top (**b**) and bottom (**c**) of the 40 mm by 40 mm board, with the functional blocks outlined and coloured by function. **d**–**f**, One recording for each sensing mode, repeated from later figures: dopamine square-wave voltammograms from Mentaid v2 (**d**; Fig. 7b), pulse waveform (**e**; Fig. 8d) and palm skin resistance during a cold pressor test (**f**; Fig. 8b). The running figure, the stack and the sensor cards in **a** are schematic and not to scale. Photographs of the board and of the breakout card are in Supplementary Fig. S26.

The top side holds a dual-core nRF5340 wireless system-on-chip, the AD5941 electrochemical front end, an FDC1004 four-channel capacitance-to-digital converter, the discrete EDA front end with its AD5593R converter, and the iontophoresis driver with an 18 V boost supply (Fig. 1b). The bottom side holds an 8 MB NOR flash, a microSD socket and the two expansion headers (Fig. 1c). A 450 mA h lithium-polymer cell, the largest that fits within the outline of the board, sits between the headers, and a sensor card of about the same footprint closes the stack on the side that faces the skin, under the board when the device is worn (Fig. 1a). A breakout card exposes every header signal for bench work on a candidate front end before a dedicated card is laid out (Supplementary Fig. S26).

Among the platforms in Table 1, only Mentaid v2 places electrochemical, EDA and capacitive front ends on the main board together with iontophoresis and two-tier local storage.

### The firmware describes itself to the mobile application

Figure 2a summarizes the hardware core, the sensor-card interface and the software layers. All supplies derive from a 3.6 V bus generated by a step-down converter (Fig. 2b). Separate low-dropout regulators feed the analog circuits, the digital circuits and the microSD card, whose supply is switched off when the card is idle. The same 3.6 V bus is routed to the headers so that a sensor card can regulate its own 3.3 V rail with 0.3 V of headroom. The 18 V boost converter for iontophoresis draws from the battery-side path through its own enable line and stays off unless stimulation is requested.

**Figure 2.**
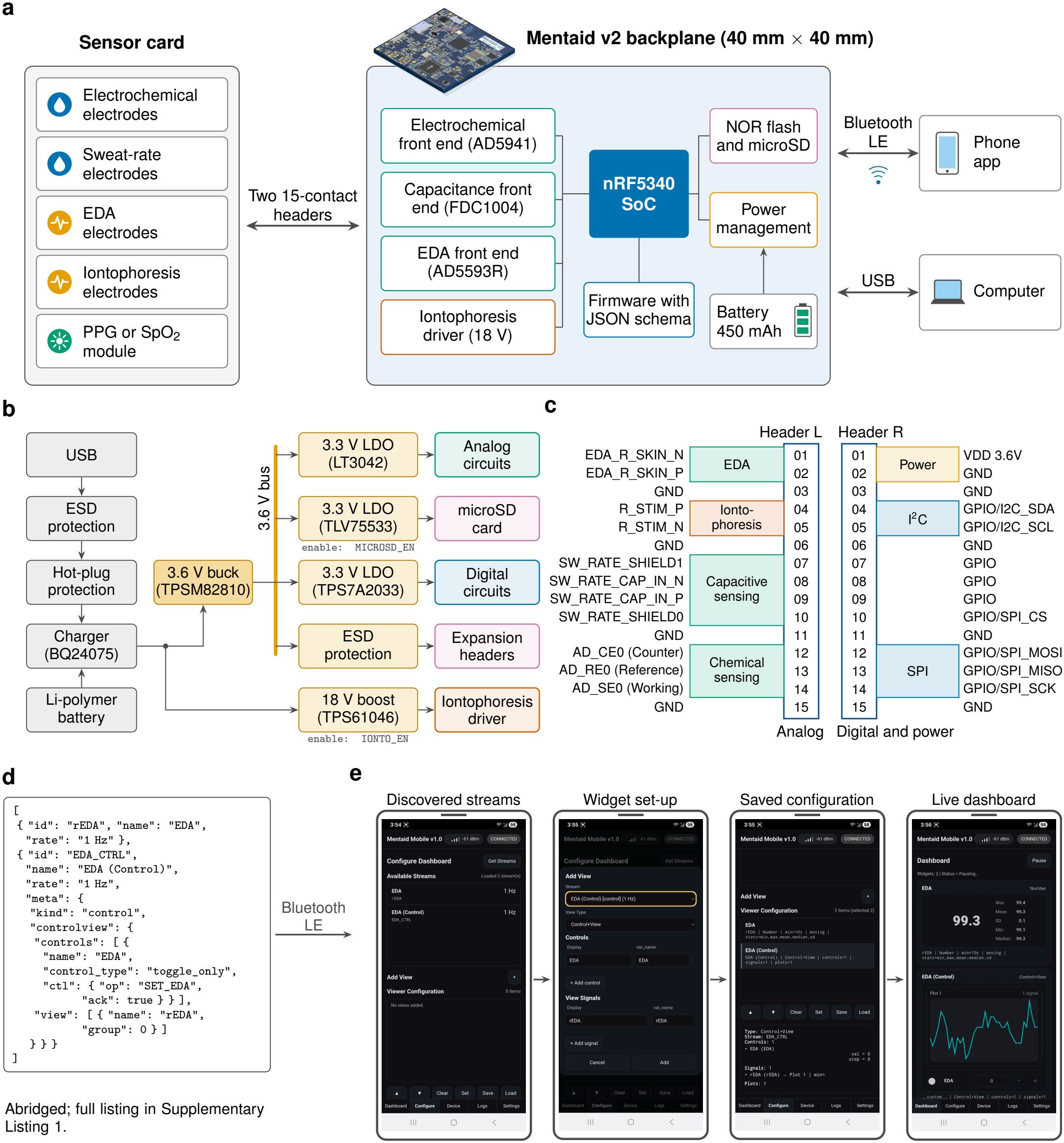
System architecture and the self-describing interface. **a**, Sensor card, backplane and hosts, with the links between them. Outline colours mark the same functional groups as in Fig. 1b,c. **b**, Power distribution. A 3.6 V bus supplies separate regulators for the analog circuits, the microSD card and the digital circuits, and is routed to the expansion headers. The 18 V iontophoresis supply draws from the battery-side path and has its own enable line. **c**, Signals on the two 15-contact headers, grouped by function. **d**, Excerpt of the JSON schema sent by the firmware, describing one EDA stream and one control. **e**, The mobile application building a dashboard from that schema.

The two headers divide by function (Fig. 2c). The left header carries the analog connections for EDA, iontophoresis, capacitive sensing with shield drives, and the three electrochemical electrodes, each group with its own ground return. The right header carries the 3.6 V supply and digital lines that can be configured as I^2^C, SPI or general-purpose signals. This grouping keeps return currents of the digital lines away from the analog inputs; it does not isolate the two domains galvanically.

Data reach the user in three ways. Recordings are written to NOR flash and transferred to microSD, a USB serial interface carries telemetry and commands, and a Bluetooth Low Energy (BLE) service connects to the mobile application. Rebooting into a mass-storage mode exposes the microSD card to a computer so that files can be copied without removing the card.

The mobile application contains no sensor-specific code. On request, the firmware sends a JSON document that lists each data stream and each control, with the operation the control invokes (Fig. 2d). The application shows these as selectable resources. The user picks streams, attaches plot, number, gauge or control widgets to them, and saves the layout (Fig. 2e). A new stream or control added in firmware therefore appears in the application without a new application build, provided its data format and widget type are among those the application already supports. New hardware still needs a firmware driver and a schema entry.

### Voltammetry and impedance agree with reference instruments

We first compared CV and SWV on Mentaid v2 with the manufacturer’s AD5941 evaluation board, using the same 9.83 kΩ resistor as the load and five power-cycled runs on each platform (Fig. 3a). The five-run mean traces of the two platforms coincide over the full ±100 µA CV sweep (Fig. 3b) and over the 158 samples of the bidirectional SWV sequence (Fig. 3c). The mean traces differed by a median of 0.21 µA in CV and 0.20 µA in SWV, and by at most 0.51 µA and 0.45 µA.

**Figure 3.**
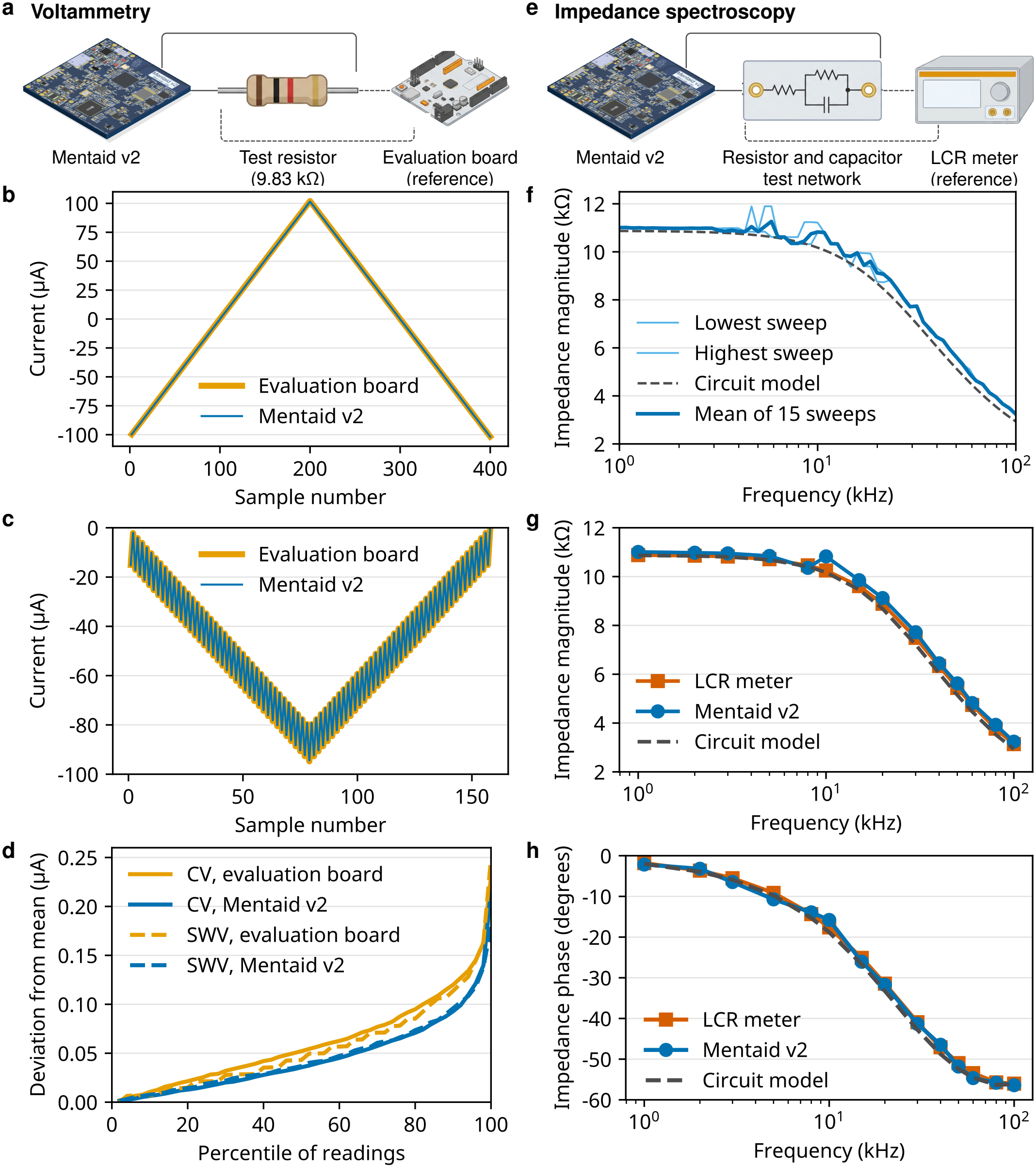
Voltammetry and impedance against bench references. **a**, Voltammetry test: Mentaid v2 and the AD5941 evaluation board measured the same 9.83 kΩ resistor in turn by cyclic voltammetry (CV) and square-wave voltammetry (SWV). **b**, CV, mean of five runs per platform (the traces overlap). The first of the 400 samples, about −91 µA on both platforms against −99.7 µA at the second, is not drawn but enters the statistics. **c**, SWV of the same load (158 samples; mean of five runs). **d**, Percentiles of the absolute deviation of each reading from its five-run mean (*n* = 2,000 readings per platform for CV and 790 for SWV). **e**, Impedance test: a resistor in series with a parallel resistor and capacitor was measured by Mentaid v2 and by an LCR meter. **f**, Impedance magnitude: mean, lowest and highest of 15 Mentaid sweeps, and the response calculated from the component values. **g, h**, Magnitude (**g**) and phase (**h**) at the 14 LCR-meter frequencies; Mentaid values are 15-sweep means interpolated to those frequencies.

Run-to-run scatter on Mentaid v2 was slightly smaller than on the evaluation board. The median absolute deviation of a reading from its five-run mean was 0.036 µA against 0.052 µA in CV, and 0.037 µA against 0.043 µA in SWV (Fig. 3d). The 95th percentiles were 0.115 µA and 0.114 µA for Mentaid v2 and 0.138 µA and 0.135 µA for the evaluation board. Expressed relative to the local mean current, the median deviations were 0.076% and 0.103% in CV (*n* = 2,000 readings per platform) and 0.088% and 0.104% in SWV (*n* = 790). We report absolute currents first because the relative measure grows without bound where the current crosses zero. The two platforms use different calibration resistors (200 Ω and 10 kΩ), and the median signed difference between them was −0.50% in CV and +0.45% in SWV; the comparison cannot assign these offsets to a cause. Distributions of all deviations are in Supplementary Figs. S18 and S19.

Impedance was tested against an independent reference. A resistor in series with a parallel resistor and capacitor (990.7 Ω, 9.885 kΩ and 611 pF) was measured in 15 Mentaid sweeps at 61 frequencies from 1 to 100 kHz, and by a Keysight E4980AL LCR meter at 14 frequencies with a matched excitation amplitude (Fig. 3e). The sweeps follow the expected roll-off (Fig. 3f). Readings deviated from the 15-sweep mean by a median of 0.05%. The spread was wider between about 3 and 22 kHz, where sweeps differed within and between the three acquisition batches, giving a 95th percentile of 3.5% and a maximum of 7.6% at 5.4 kHz (*n* = 915). Relative to the LCR meter, the magnitude error had a median of 2.13% and a mean of 2.41%, and peaked at 5.64% at 10 kHz (Fig. 3g). Phase differed from the LCR meter by a mean absolute value of 0.74° (Fig. 3h). Because the network was measured with its interconnects and without fixture de-embedding, these errors include any parasitics of the test assembly. Supplementary Fig. S20 shows all sweeps and the deviation distributions.

### Resistive, capacitive and stimulation channels track bench references

The EDA front end is a ratiometric two-amplifier circuit that converts the resistance of the skin between two electrodes, modelled as a resistance *R*_skin_ in parallel with a capacitance *C*_skin_, to a voltage (Fig. 4a,b). We replaced the skin with precision resistors from 10 kΩ to 3 MΩ. Without correction, the reconstructed resistance was low by about 8% at 10 kΩ and high by about 3% at 3 MΩ. A fourth-order polynomial fitted to 13 calibration loads reduced the error to at most 0.30% on those loads and, without refitting, to at most 0.40% on 15 further loads (median 0.11%; Fig. 4c). Every corrected point lies inside *±*0.5% (calibration loads in Supplementary Fig. S23).

**Figure 4.**
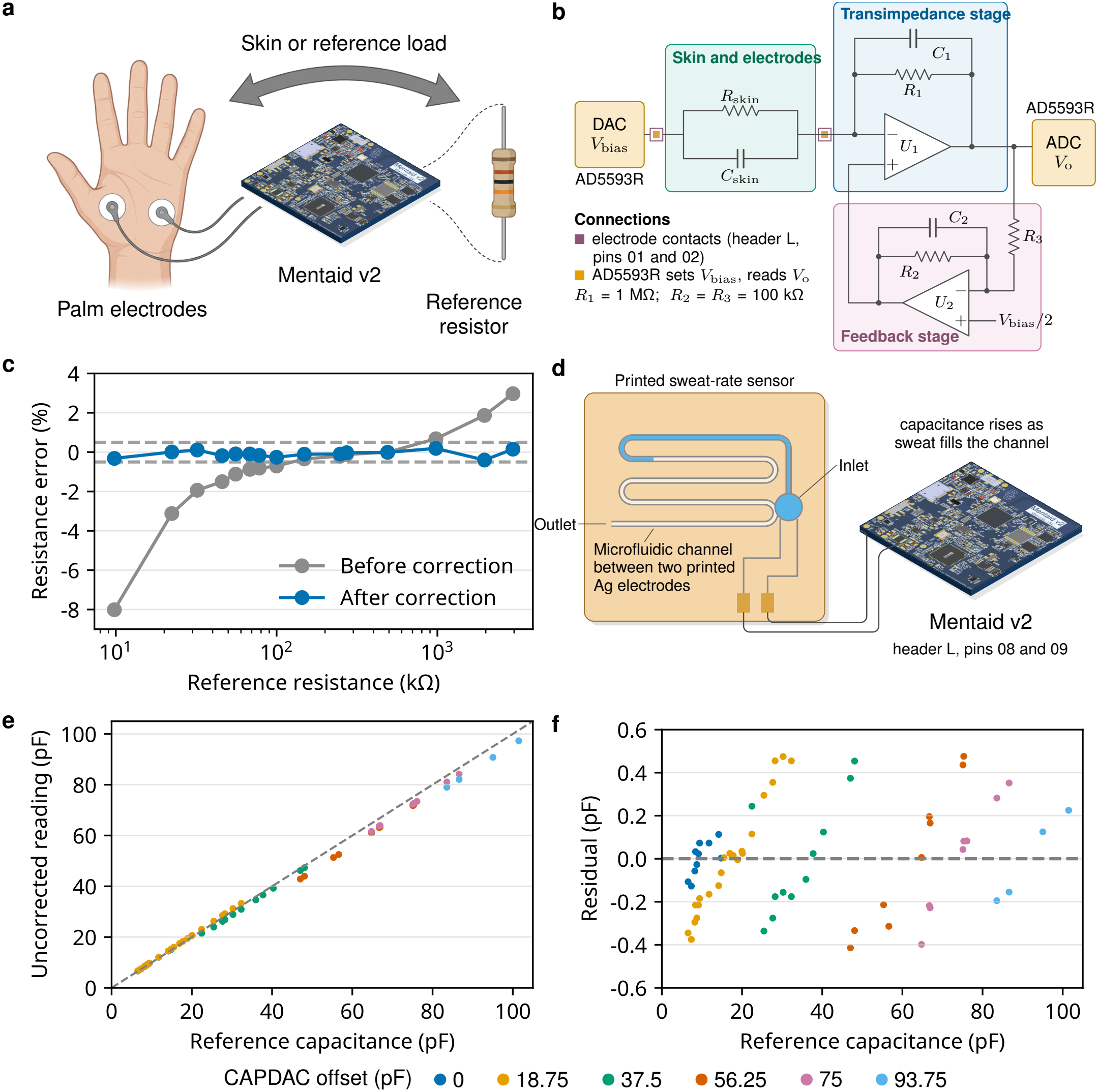
Skin-resistance and capacitance channels. **a**, Electrodermal measurement. Two electrodes connect the skin of the palm to the front end; in the bench tests a reference resistor took the place of the skin. **b**, Front-end circuit adapted from ref. 43, coloured by function. A digital-to-analog channel of the AD5593R sets the bias *V*_bias_ across the skin, drawn as *R*_skin_ in parallel with *C*_skin_ and connected at pins 01 and 02 of header L. The transimpedance stage (*U*_1_, *R*_1_, *C*_1_) converts the skin current to the voltage *V*_o_, which the same converter digitizes. The feedback stage (*U*_2_, *R*_2_, *R*_3_, *C*_2_), referenced to *V*_bias_*/*2, returns a low-pass-filtered copy of the output to the non-inverting input of *U*_1_. **c**, Error of the reconstructed resistance against reference resistors for the 15 validation loads, before and after the polynomial correction fitted on 13 separate loads. Dashed lines mark *±*0.5%. **d**, An intended use of the capacitive channel, drawn after the printed sweat-rate sensor of ref. 16: two printed silver electrodes run along a serpentine microfluidic channel, and the capacitance between them rises as sweat advances from the inlet. The sensor connects at pins 08 and 09 of header L. The drawing is not to scale, and the data in **e** and **f** were taken with reference capacitors in place of such a sensor. **e**, Raw capacitance readings against reference capacitance at six CAPDAC offset settings (*n* = 64); the dashed line is unity. **f**, Residual after subtracting the mean offset of each setting (in-sample correction). Colours in **e** and **f** mark the offset setting.

The capacitive channel is meant for electrode structures such as the printed electrode pair that lines the channel of a microfluidic sweat-rate sensor ^16,17^ (Fig. 4d), and was characterized here with reference capacitors. It measures within a ±15 pF window that an internal offset converter (CAPDAC) can shift by up to about 100 pF. Across six offset settings and 39 reference capacitances from 6.54 to 101.48 pF, the 64 raw readings followed the reference with slopes between 1.019 and 1.032 and *R*^2^ *>* 0.999 within every setting (Fig. 4e; Supplementary Table S6). Each setting carried its own offset. Subtracting the mean offset per setting lowered the mean absolute error from 1.57 pF to 0.20 pF, with a maximum of 0.48 pF (Fig. 4f; Supplementary Fig. S21). The offsets were estimated and evaluated on the same readings, so this figure describes linearity after an in-sample correction and is not an independent test of accuracy. The residuals also keep a slope within each setting, which a gain term would remove.

The iontophoresis driver sets its current through a transistor stage controlled by a digital-to-analog converter (Fig. 5a). With 3.3 kΩ and 10 kΩ loads, the current measured by an external meter rose at about 0.94 mA/V of control voltage and levelled off at 1.11 mA, where a series current-regulating diode limits it (Fig. 5b; transconductance in Supplementary Fig. S22). With 47 kΩ the current stopped at 0.37 mA, which corresponds to 17.3 V across the load and marks the compliance limit of the 18 V supply. The board reports the delivered current through a separate shunt and amplifier. Over the control range in which this readback is not saturated, its median absolute error against the external meter was 0.06%; 118 of 123 readings were within *±*0.5% and the largest error was 1.24% (Fig. 5c). All five readings outside *±*0.5% came from the 47 kΩ load. The readback saturates near 1.0 mA, below the hardware limit, so currents above that value are limited but not measured on board.

**Figure 5.**
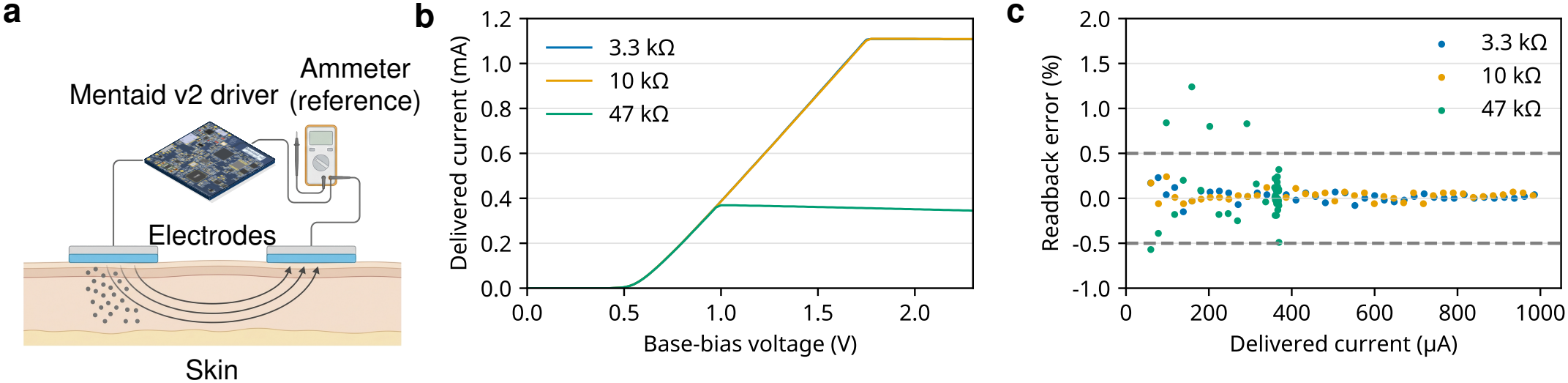
Iontophoresis driver. **a**, Principle. The driver passes a set current between two electrodes on the skin. In the bench tests a resistor replaced the skin and an external meter in series measured the delivered current. **b**, Delivered current against control voltage (the base bias of the output transistor) for three resistive loads. The 3.3 kΩ and 10 kΩ traces overlap. **c**, Error of the on-board current readback against the external meter (41 readings per load). Dashed lines mark *±*0.5%.

### All functions run together on about 55 mW

A wearable instrument must do several things at once, so we ran every function in one 10-minute schedule (Fig. 6a). EDA and PPG were sampled at a nominal 200 Hz throughout and recorded to flash. Iontophoresis at 500 µA, set beforehand over BLE from the mobile application, ran for 30 s twice, and four 61-point impedance sweeps ran outside the stimulation periods, two between them and two after the second. Test loads stood in for skin and electrodes. The schedule was executed three times from USB power and three times from a source at the battery terminals.

**Figure 6.**
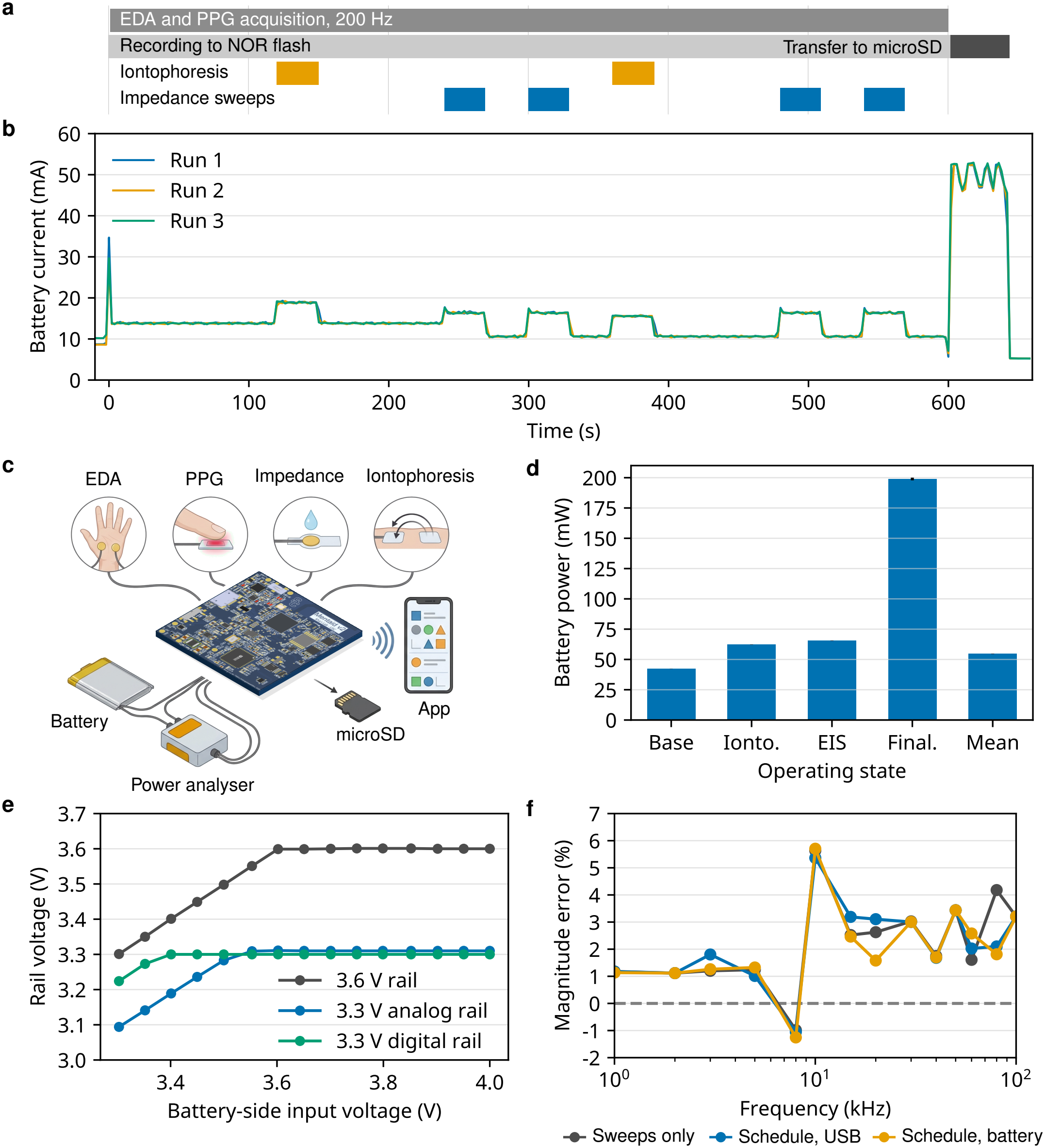
Concurrent operation and power. **a**, The 10-minute schedule, drawn on the time axis of **b**. The dark segment marks finalization of the recording on microSD. **b**, Battery-side current in three runs (2 s means; supply 4.0 V). **c**, Functions exercised together, with test loads in place of skin and electrodes. For the power measurements the power analyser supplied the board at the battery terminals and no battery was fitted. **d**, Battery-side power by operating state (mean of three runs; error bars, s.d., are smaller than the line width for most bars). Base, acquisition and recording only; Ionto., iontophoresis; EIS, impedance sweep; Final., finalization on microSD; Mean, average over the 600 s schedule. **e**, Supply rails as the battery-side input voltage is lowered. **f**, Impedance magnitude error against the LCR meter for sweeps run alone (15 sweeps) and within the full schedule on USB power or the battery-side supply (12 sweeps each).

All 84 scheduled actions in the six runs reported success, and each of the 24 impedance sweeps contained all 61 points. Acquisition began about 1.1 s after the schedule started; the 66 later actions were dispatched within 3 ms of their programmed times. The recorded sample counts corresponded to 198.9 Hz for EDA and 200.5 Hz for PPG (Supplementary Section S6). During stimulation the board reported a mean current of 501.0 µA on USB power and 500.9 µA on the battery-side supply.

The battery-side current shows each function as a step that repeats across the three runs (Fig. 6b; arrangement in Fig. 6c). Mean power over the 600 s schedule was (54.56 ± 0.14) mW (mean *±* s.d., *n* = 3), or 32.7 J per run. Acquisition and recording alone drew (42.37 ± 0.07) mW; stimulation added about 19.9 mW and an impedance sweep about 23.0 mW (Fig. 6d). The largest draw came after the schedule, when the recording was finalized on microSD: (198.9 ± 1.1) mW for about 42 s. With this step, one full cycle of 642 s used about 41.1 J. This is an average of 64 mW, or about 16 mA at 4.0 V, a discharge rate of about 0.036C for the 450 mA h cell. If 75% to 80% of the nominal energy of the cell (1.67 W h) is delivered between 4.2 V and a provisional cut-off of 3.5 V, an engineering assumption based on the voltage curves reported for lithium-ion cells ^44^, the board would repeat this cycle, finalization included, at the same timing and sampling rates for an estimated 19.5 to 20.8 hours. During the first 270 s the background was about 3 mA higher than later in the run. We have not identified the source of this offset and did not use that interval for the increments above.

Two checks address whether sharing a supply degrades the measurements. First, as the battery-side voltage was lowered from 4.0 to 3.3 V, the 3.6 V bus followed the input once it fell below about 3.6 V, while both 3.3 V rails stayed within 1% down to 3.5 V (Fig. 6e). Second, the impedance error against the LCR meter under the full schedule was similar to that of impedance sweeps run alone: medians of 2.06% on USB power and 1.76% on the battery-side supply, against 2.13% alone (Fig. 6f). Sweeps and stimulation did not overlap in this schedule, so the result does not cover impedance measurement during stimulation.

### Dopamine voltammetry and on-body recordings

To test the electrochemical front end on an analyte, we recorded SWV of dopamine in phosphate-buffered saline (PBS) at six concentrations from 1 nM to 100 µM on screen-printed gold electrodes, and repeated the series on a PalmSens potentiostat with a second electrode (Fig. 7a). After subtraction of each instrument’s PBS response, both produced an oxidation peak near 40 mV that grew with concentration (Fig. 7b,c). The Mentaid v2 peak current rose from (2.23 ± 0.27) µA at 1 nM (*n* = 9 sweeps) to (6.26 ± 0.24) µA at 100 µM (*n* = 7; mean *±* s.d.; Fig. 7d; individual sweeps in Supplementary Fig. S24). PalmSens currents were lower at every concentration, by about 2.1 µA at 1 nM and 0.3 µA at 100 µM. The two instruments used different electrodes, so this difference cannot be attributed to the electronics. Neither response was linear in the logarithm of concentration over the full range. The reported Mentaid potentials were offset from PalmSens by about 22.7 mV; shifting the Mentaid axis by −22.5 mV, the SWV amplitude plus one potential step, aligned the peaks. This is consistent with a difference in how the two instruments report the staircase potential, which we did not confirm independently.

**Figure 7.**
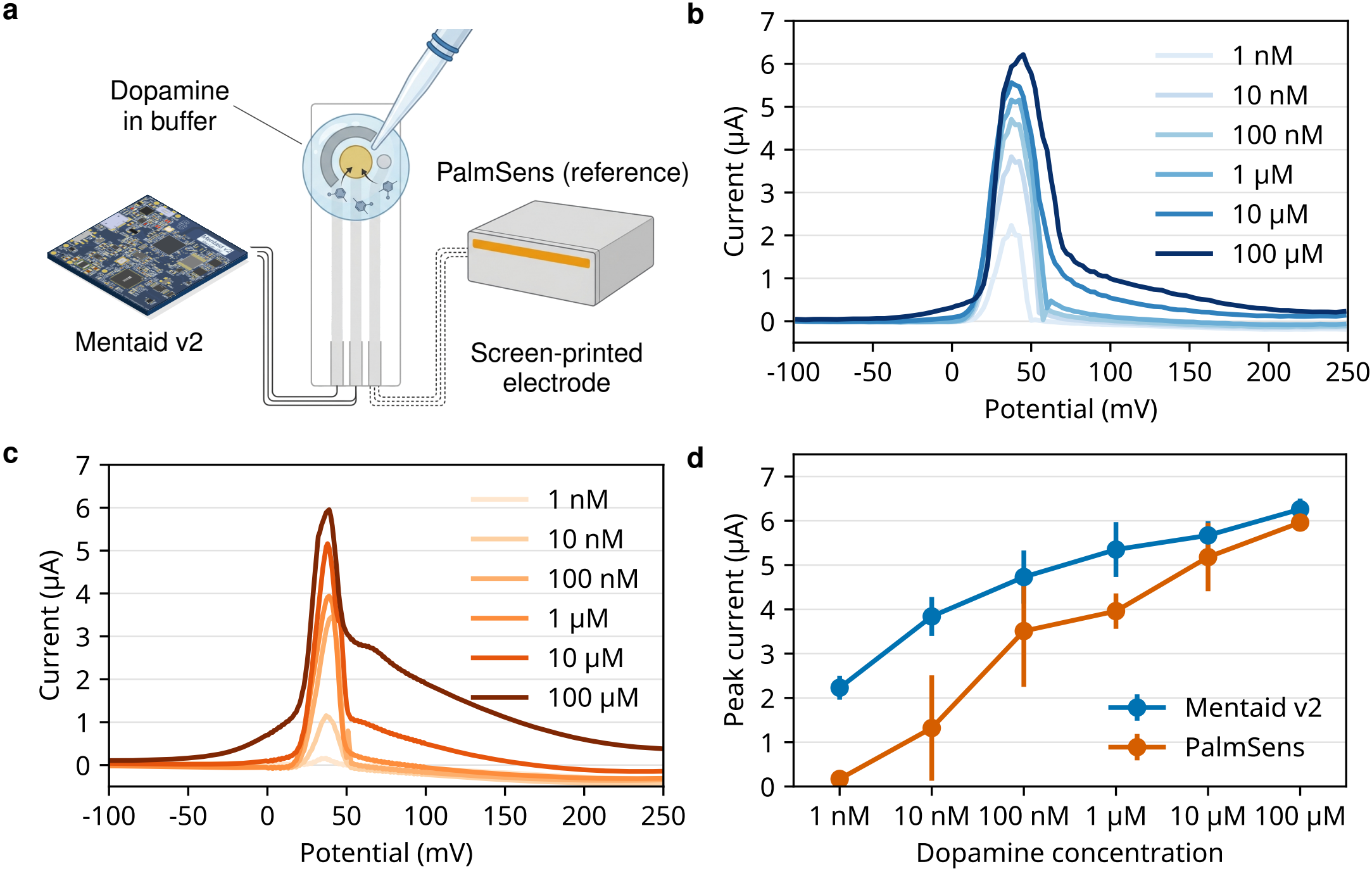
Dopamine voltammetry. **a**, Measurement. Dopamine in buffer was placed on a screen-printed sensor read by Mentaid v2, and the series was repeated with a PalmSens potentiostat. Each instrument used its own sensor; the drawing shows one. **b, c**, Square-wave voltammograms after subtraction of the buffer response, recorded with Mentaid v2 (**b**; potential axis shifted by −22.5 mV) and with the PalmSens potentiostat (**c**). Curves are means of the retained sweeps at each concentration. **d**, Peak current against concentration (mean *±* s.d.; Mentaid v2, *n* = 9, 4, 4, 5, 5 and 7 sweeps from lowest to highest concentration; PalmSens, *n* = 4, 3, 3, 2, 2 and 3).

One participant then wore Mentaid v2 and a Shimmer3 GSR+ unit during a cold pressor test. Both devices recorded skin resistance from the palm through neighbouring pairs of electrodes, and each recorded PPG from a different finger, Mentaid v2 with a MAX30102 sensor working in reflection mode ^45^ (Fig. 8a,c). The two skin-resistance traces rose and fell together over the 561 s recording (*r* = 0.94 at 1 Hz; Fig. 8b). Their absolute values did not match: Mentaid v2 read 683 to 1948 kΩ and Shimmer 498 to 980 kΩ, and the Shimmer trace showed sharper transitions, in part because the Mentaid trace was median-filtered. Each device used its own electrodes, so some difference is expected. Both PPG channels resolved individual heartbeats (Fig. 8d; further windows in Supplementary Fig. S25). Pulse rate computed in 28 consecutive 20 s windows ranged from 74.5 to 85.9 beats/min and differed between the devices by a mean of 0.09 and at most 0.24 beats per minute (Fig. 8e). Recordings during two arithmetic tasks are in Supplementary Section S10. These data come from a single participant and show that the platform records usable signals on the body. They do not establish accuracy across people or conditions.

**Figure 8.**
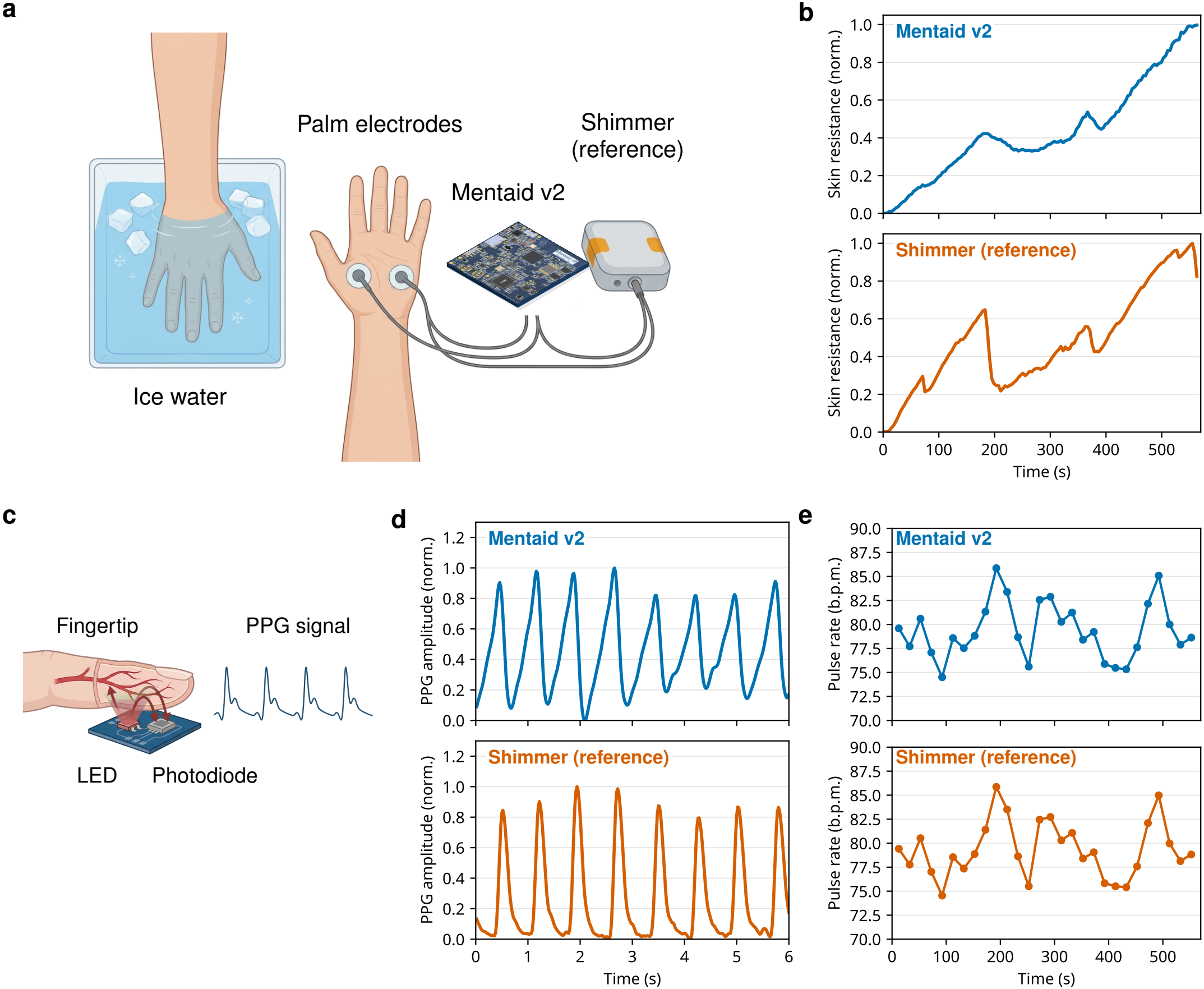
Recordings from one participant. **a**, Cold pressor test. One hand was immersed in ice water while Mentaid v2 and a Shimmer3 GSR+ unit recorded palm skin resistance, each through its own electrodes. The drawing is schematic and electrode placement is indicative. **b**, Palm skin resistance during the test, each trace scaled to its own range (one value every 4 s). **c**, Reflective PPG at a fingertip, the site used by both devices. Light from an LED scatters in the tissue and part of it returns to a photodiode, so the detected intensity follows the pulse. **d**, Six seconds of PPG from the middle of the recording, each trace scaled to its own range; the Mentaid trace is band-pass filtered and inverted, and the traces were not aligned in time. **e**, Pulse rate in consecutive 20 s windows. In **b, d** and **e** the upper panel shows Mentaid v2 and the lower panel the Shimmer reference, on identical axes.

Table 2 collects the bench results.

**Table 2.** Bench characterization of Mentaid v2. Repeatability is the median absolute deviation of a reading from the mean of repeated runs. Capacitance error is evaluated after an in-sample offset correction per CAPDAC setting.

| **Function** | **Quantity** | **Value** |
|---|---|---|
| Electrochemistry (AD5941) | CV repeatability | 0.036 µA (0.076%) |
|  | SWV repeatability | 0.037 µA (0.088%) |
|  | EIS magnitude repeatability, 1 to 100 kHz | 0.05% (95th percentile 3.5%) |
|  | EIS magnitude error against LCR meter | median 2.13%, maximum 5.64% |
|  | EIS phase difference against LCR meter | mean absolute 0.74° |
| EDA front end | Tested resistance | 10 kΩ to 3 MΩ |
|  | Error after calibration, independent loads | at most 0.40% |
| Capacitance (FDC1004) | Tested capacitance | 6.54 to 101.48 pF |
|  | Slope and *R*<sup>2</sup> per CAPDAC setting | 1.019 to 1.032; > 0.999 |
|  | Mean absolute error, in-sample correction | 0.20 pF |
| Iontophoresis | Current limit, 3.3 kΩ and 10 kΩ loads | 1.11 mA |
|  | Compliance, 47 kΩ load | 17.3 V at 0.37 mA |
|  | Readback error, unsaturated range | median 0.06%, maximum 1.24% |
| System | Power, all functions scheduled | 54.6 mW at 4.0 V |
|  | Scheduled actions completed | 84 of 84 |
|  | Lowest input with 3.3 V rails within 1% | 3.5 V |

## Discussion

Mentaid v2 shows that the analog front ends for voltammetry, impedance, skin resistance and capacitance can share one small battery-powered board with a stimulation driver, and that they keep their bench performance when they share it. The impedance error against an LCR meter was similar whether the sweeps ran alone or inside a schedule that also sampled two channels at 200 Hz, recorded to flash and delivered iontophoresis in other intervals. The whole schedule cost about 55 mW.

Three design choices carry most of this result. The 3.6 V distribution bus gives every analog block, on the board or on a sensor card, its own regulator with a fixed headroom, at the price of a lower limit of about 3.5 V on the battery-side input. The 18 V stimulation supply is fed from the battery-side path and is off by default, which keeps its switching away from the measurement supplies when it is not needed. And the headers separate analog groups, each with its own return, from the digital lines. None of these amounts to galvanic isolation, and none by itself establishes that the stimulation path is safe for a wearer.

The schema-based interface addresses a cost that hardware papers rarely count. Exposing a new stream or control takes a schema entry and a handler in firmware; the application picks it up at the next connection. The limit of this approach is the widget set. A measurement that needs a new kind of display or a new transport still requires application work.

Against existing platforms, the contribution is integration and evidence of joint operation, not any single specification. Commercial multimodal wearables record EDA and PPG but not electrochemistry ^24,25^. Modular research cores have so far concentrated on biopotential and optical cards ^33,35^. Wearable potentiostats offer more channels or techniques than the single AD5941 used here ^41^, and Biocoin combines electrochemical sensing with iontophoresis ^42^. Mentaid v2 adds capacitive sensing, an expansion interface for further analog cards, two-tier storage and a measured account of all functions running together.

The study has clear limits. The on-body recordings come from one participant and one session, with each device on its own electrodes, so they support feasibility only. The capacitive offsets were fitted and evaluated on the same readings. The impedance error reached 5.6% at 10 kHz, and individual sweeps deviated from their mean by up to 7.6% between 3 and 22 kHz; we have not yet traced either effect. Iontophoresis was characterized on resistors only. The driver is designed to switch the current off when contact with the skin is lost, but this protection has not been tested systematically, and no other fault or safety testing is reported. Connecting or removing a sensor card under power was not validated. The dopamine experiment used different electrodes on the two instruments and did not measure a detection limit or selectivity. The concurrency test used test loads and did not overlap impedance sweeps with stimulation. Finally, power was measured from a bench source at 4.0 V and not over a battery discharge, so the run time of 19.5 to 20.8 hours is an estimate.

The next steps follow from these limits: a multi-participant study with shared electrodes and a clinical-grade reference, an independent capacitance calibration with a gain term, impedance measurements during stimulation, and sensor cards that use the analog header for electrode arrays. Because the backplane, the schema and the storage path do not change between these experiments, a new sensor needs only a card, a firmware driver and a schema entry.

## Methods

### Hardware

#### Processing and storage

The backplane uses a dual-core Nordic nRF5340 system-on-chip ^46^. The application core runs sensing, data handling and storage, and the network core runs the BLE controller. Storage has two tiers. An 8 MB Macronix MX25R6435F NOR flash, accessed over quad SPI at 32 MHz, is divided into 4 kB-aligned regions for acquisition logging, diagnostics, BLE spooling and configuration, and is managed by a lightweight file system. A microSD card with a FAT file system provides higher capacity; its regulator is disabled when the card is inactive.

#### Communication

The firmware has two USB personalities selected by reboot. In normal mode a USB Communication Device Class serial interface carries telemetry and commands; the commands `$MODE_MSD` and `$MODE_NORMAL` switch personality. In mass-storage mode the microSD volume is exposed to the host while the serial interface remains available. A custom BLE Generic Attribute Profile service carries the schema, subscribed telemetry and acknowledged control commands.

#### Expansion interface

Two 15-contact board-to-board connectors with 1.27 mm pitch carry the signals shown in Fig. 2c. Sensor cards have a footprint of about 40 mm by 40 mm and are powered from the 3.6 V bus within its current budget. Cards that need higher voltages generate them locally.

#### Power

A 450 mA h, 3.7 V lithium-polymer cell (LP503030) or USB supplies the board. The USB input passes through an electronic fuse and a BQ24075 charger and power-path controller. A TPSM82810 step-down converter generates the 3.6 V bus. An LT3042 regulator supplies the analog 3.3 V rail, a TPS7A2033 the digital rail and a TLV75533 the microSD card. A TPS61046 boost converter, fed from the battery-side path and controlled by its own enable line, generates the nominal 18 V stimulation supply. Schematics are in Supplementary Section S2.

#### Protection and layout

Exposed signal paths carry electrostatic-discharge protection chosen for low leakage and capacitance on the analog lines. The four-layer board routes analog signals apart from digital signals where practical and uses local filtering and decoupling on each supply.

#### Electrochemical front end

An AD5941^47^ provides the potentiostat amplifier, programmable transimpedance paths, waveform generation, a 16-bit converter and a discrete Fourier transform engine. It is controlled over SPI and runs CV, SWV and EIS. Its calibration resistor is a 200 Ω thin-film part (Panasonic ERA2AEB201X).

#### Capacitive channel

An FDC1004^48^ with active shield drivers is read over I^2^C. Each input converts over ±15 pF; the CAPDAC offsets the window by up to about 100 pF.

#### EDA front end

The circuit of Fig. 4b follows the feedback topology of Poh *et al*. ^43^, with *R*_1_ = 1MΩ and *R*_2_ = *R*_3_ = 100kΩ. An AD5593R 12-bit converter (internal 2.5 V reference, unity gain) supplies the bias through a digital-to-analog channel and digitizes the output. For the general case the skin resistance is

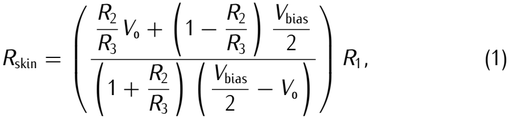

which for *R*_2_ = *R*_3_ and an output corrected for offset and gain, *V*_corr_, reduces to

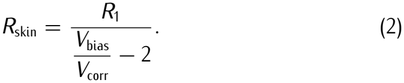

*V*_bias_ was 2 V. The firmware performs this reconstruction and can apply supplied polynomial coefficients before reporting resistance.

#### Iontophoresis driver

A digital-to-analog channel of the AD5593R drives an emitter-degenerated bipolar transistor supplied from the 18 V rail ^37,49,50^. A series S-102T current-regulating diode limits the current, and the driver is designed to switch the current off when contact with the skin is lost. Readback uses a separate 49.9 Ω shunt and an INA190A2 amplifier (gain 50), giving 2.495 V/mA; with the 2.5 V converter range the readback saturates near 1.002 mA.

### Firmware schema and mobile application

The firmware holds a project-specific JSON schema of streams and controls (Supplementary Listing 1). The mobile library answers schema requests, manages stream subscriptions and dispatches control requests to registered callbacks, returning an acknowledgement or an error. Mentaid Mobile v1.0 was used for all experiments.

### Reference instruments

Voltage, current and resistance references were measured with a Keysight 34470A multimeter, averaging 100 to 1,000 readings per point. Capacitance and impedance references were measured with a Keysight E4980AL LCR meter. The Analog Devices EVAL-AD5941ELCZ evaluation board, driven by an nRF5340 development kit, served as the comparison platform for CV and SWV; it is not a calibrated current reference.

### Voltammetry comparison

Both platforms measured the same resistor (nominal 10 kΩ, measured 9.83 kΩ) under USB power without a battery. The evaluation board uses a 10 kΩ calibration resistor (Panasonic ERA3ARB103V). Five runs were taken on each platform with a power cycle before each run, and all runs on one platform were completed before the other. CV used a programmed ramp from −1 V to 1 V and back, with 400 samples per run, a ramp duration of 10 s and a 5 ms delay setting. SWV ramped from 0 to 920 mV in 20 mV increments at 10 Hz with 100 mV amplitude, in both directions, giving 158 samples per run.

### Impedance characterization

The test network was a 990.7 Ω resistor in series with a 9.885 kΩ resistor and 611 pF capacitor in parallel (individually measured values). Mentaid v2 acquired 15 sweeps in three batches of five at 61 logarithmically spaced frequencies from 1 to 100 kHz, with 15 mV peak-to-peak excitation and no d.c. bias. The LCR meter measured the same assembled network at 14 frequencies with 5.3 mV r.m.s. excitation. For comparison, the real and imaginary parts of each Mentaid sweep were interpolated separately in logarithmic frequency to the LCR frequencies; magnitude and phase were then computed and averaged over sweeps. The model curve is *Z*(*f*) = *R*_2_ + *R*_1_*/*(1 + j2*πfR*_1_*C*_1_), where *R*_2_ is the series resistor and *R*_1_ and *C*_1_ are the parallel resistor and capacitor of this network.

### Capacitance characterization

Reference capacitances were measured with the LCR meter at 24 kHz and 1.2 V in parallel-capacitance mode, with the fixture baseline accounted for. The FDC1004 was read at six CAPDAC settings from 0 to 93.75 pF, giving 64 readings over 39 reference values. For each setting, the mean signed error of its readings was subtracted from those same readings.

### EDA characterization

Reference resistors were measured with the multimeter and cross-checked with the LCR meter at 20 Hz; the two instruments differed by a mean of 0.067% and at most 0.21% over 19 paired readings. Mentaid v2 ran on battery at 10 samples per second. The first 25 samples were discarded and the median of 1,000 samples was taken for each load. Nineteen calibration measurements were consolidated into 13 fitting points, and 15 further loads formed the validation set. An effective zero of 0.1 mV and a 499.942 kΩ reference load were used for offset and gain compensation. A fourth-order polynomial was fitted to the 13 points with a normalized minimax criterion and applied to the validation loads without refitting. The standard deviation of the logged voltage at each load was 0.065 to 0.099 mV.

### Iontophoresis characterization

Delivered current into 3.3 kΩ, 10 kΩ and 47 kΩ resistors was measured with the multimeter in series while the control voltage was stepped in 25 mV increments. Readback error was evaluated for control voltages from 0.625 to 1.625 V, where the readback is not saturated (41 points per load, 123 in total).

### Concurrent operation and power

Six 600 s schedules were executed by the device, three on USB power and three with a Nordic Power Profiler Kit II in source mode at the battery terminals (programmed 4.000 V, 3.974 V at the terminals), with no battery fitted. EDA and an external MAX30102 PPG sensor were sampled at a nominal 200 Hz and recorded locally. Iontophoresis at 500 µA, set over BLE before the schedule, ran for 30 s from 120 and 360 s. Impedance sweeps of 61 points started at 240, 300, 480 and 540 s. Acquisition stopped at 600 s and recording at 602 s, followed by finalization. The EDA and iontophoresis test loads were 148.2 kΩ and 5.496 kΩ. Source current was sampled at 1 kHz and aligned to the start of the schedule. Power by state was averaged over stable intervals after 300 s; increments for stimulation and impedance are relative to the acquisition-only background in the same part of the run. Details are in Supplementary Sections S6 and S8.

For the regulation test, an external source at the battery-side input was stepped from 4.00 to 3.30 V in 0.05 V steps during PPG acquisition while the three rails and the input current were recorded (Supplementary Section S7).

### Dopamine voltammetry

Two screen-printed sensors with gold working and counter electrodes and an Ag/AgCl ink reference were used, one with Mentaid v2 and one with a PalmSens potentiostat. After a PBS baseline, dopamine was added cumulatively to 50 µL of PBS to reach six nominal concentrations from 1 nM to 100 µM (Supplementary Section S5.5). Mentaid v2 applied a staircase from −200 to 500 mV with 2.5 mV steps, 20 mV amplitude, 25 Hz frequency, an 18 ms sample delay, 8 s stabilization and a 100 kΩ feedback resistance. The differential current is the upper-pulse minus the lower-pulse current. The analysis retained 39 complete 280-point Mentaid sweeps and 19 PalmSens measurements. Each instrument’s mean PBS response was subtracted point by point. The peak was taken as the maximum between 20 and 100 mV on the unshifted axis. No smoothing or interpolation was applied.

### Human recordings

One participant took part under a protocol approved by the Institutional Review Board of the University of Southern California (HS-25-00142) and gave written informed consent before the procedures. In the cold pressor test the dominant hand was immersed in ice water for three minutes ^51^, preceded and followed by three minutes of rest. Two arithmetic tasks were recorded separately. Mentaid v2 and a Shimmer3 GSR+ unit ^52^ recorded palm EDA and finger PPG at the same time. The Mentaid EDA electrodes were placed on the palm next to the Shimmer electrodes. Mentaid v2 recorded PPG with a MAX30102 sensor on one finger, and the Shimmer optical probe was on another finger.

Mentaid EDA resistance was filtered with a centred 801-sample moving median and fourth-order zero-phase Butterworth band-stop filters at 0.08, 0.3, 0.6 and 0.9 Hz (0.1 Hz wide). Shimmer resistance was used as exported. Both traces were then sampled at one-second intervals by linear interpolation over their common window (3 to 563 s, 561 values), and the Pearson correlation was computed on these series. For display, each trace was scaled to its own range. Mentaid PPG was band-pass filtered (fourth-order zero-phase Butterworth, 0.35 to 6 Hz) and inverted; Shimmer PPG was used as exported.

For pulse rate, the processed Mentaid signal and the exported Shimmer signal were each band-pass filtered from 0.5 to 4 Hz (fourth-order zero-phase Butterworth) and cut into consecutive 20 s windows on their own time bases. The rate in a window is the frequency of the largest peak, between 0.5 and 4 Hz, of the periodogram of the mean-removed, Hann-windowed segment zero-padded to 2^18^ points.

### Statistics

Repeatability in CV and SWV is the deviation of a reading from the mean of the five runs of the same platform at the same sample position, reported in microamperes and, where stated, relative to the magnitude of that mean. Differences between platforms compare the five-run means, or individual Mentaid readings with the evaluation-board mean for the signed percentage. Impedance repeatability is the deviation of a magnitude from the mean of the 15 sweeps at the same frequency. No observations were excluded. Values are given as mean *±* sample standard deviation or as medians, as stated.

### Use of large language models

During the preparation of this work, the authors used ChatGPT (OpenAI) and Claude (Anthropic) to improve the clarity, flow and grammar of the text. The authors reviewed and edited the content and take full responsibility for the content of the publication.

## Data availability

All data supporting the findings of this study are included in the main text and the Supplementary Information.

## Code availability

The code is available from the corresponding author upon request.

## Acknowledgements

This work was supported by the National Institutes of Health (R61MH135407). M.F. acknowledges support from the Schlumberger Foundation Faculty for the Future fellowship. The funders played no role in study design, data collection, analysis and interpretation of data, or the writing of this manuscript.

## Author contributions

T.S.A. and Y.K. conceived the work. T.S.A. designed the hardware, the firmware and the related software. M.F. helped with data collection. Y.K. supervised the work and acquired funding.

