## Supplementary Information for "A modular wearable platform for simultaneous biochemical, biophotonic, and bioelectronic sensing"

[a] Ming Hsieh Department of Electrical and Computer Engineering, University of Southern California, Los Angeles, CA 90007, USA
[b] The Institute for Technology and Medical Systems (ITEMS), Keck School of Medicine, University of Southern California, Los Angeles, CA 90007, USA
[c] Alfred E. Mann Department of Biomedical Engineering, University of Southern California, Los Angeles, CA 90007, USA
[*] Corresponding author. Email: yasser.khan@usc.edu


#### This file includes

Supplementary Sections S1 to S11
Supplementary Figures S1 to S26
Supplementary Tables S1 to S6
Supplementary Listing 1
Supplementary references

#### Contents



- **S1 Scope and Organization of the Supplementary Materials 3**
  - S1.1 Organization of the supplementary document 3
  - S1.2 Evidence mapping and interpretation 3
- **S2 Supporting Hardware Implementation 4**
  - S2.1 Iontophoresis driver and current-readback circuitry 4
  - S2.2 Power distribution and regulation circuitry 4
- **S3 Supporting Iontophoresis Current-Driver Characterization 9**
  - S3.1 Measurement setup and reference-current sweeps 9
  - S3.2 Current-readback headroom and selected-interval comparison 9
  - S3.3 Supporting experimental data and analysis notebook 9
- **S4 Supporting EDA Resistance Characterization 10**
  - S4.1 Measurement acquisition and reference values 10
  - S4.2 Calibration analysis and interpretation of voltage dispersion 10
  - S4.3 Supporting experimental data and analysis notebook 10
- **S5 Supporting Electrochemical Characterization 11**
  - S5.1 CV and SWV comparison: settings and analysis records 11
  - S5.2 EIS-only acquisition and data verification 11
  - S5.3 Batch-level repeatability and LCR comparison 11
  - S5.4 Supporting evidence 11
  - S5.5 Laboratory electrochemical sensing validation 11
- **S6 Concurrent Multimodal System Operation 13**
  - S6.1 Experimental sequence 13
  - S6.2 Scheduler and acquisition integrity 13
  - S6.3 Iontophoresis current telemetry 13
  - S6.4 EIS under concurrent operation 14
  - S6.5 Supporting evidence 15
- **S7 Battery-Input Voltage Regulation 16**
  - S7.1 Voltage-sweep characterization 16
  - S7.2 PPG recording continuity 16
- **S8 Full-Load Power Consumption 18**

**S9 Data, Analysis, and Reproducibility** **20**

**S10 Human-Participant Feasibility Validation** **21**

**S11 Additional Characterization Figures, Capacitance Table and Schema Listing** **23**

### S1 Scope and Organization of the Supplementary Materials

This document supplements the main text with circuit schematics, experimental methods, additional results, and a record of the data and analysis files.

#### S1.1 Organization of the supplementary document

Sections S2–S5 provide hardware, iontophoresis, EDA, and electrochemical characterization details. Section S6 documents concurrent system operation; Section S7 reports battery-input regulation and PPG continuity. Section S8 reports the battery-input power characterization from three runs. Section S9 indexes datasets and notebooks. Section S10 presents additional human-participant EDA and PPG comparisons from the Easy Math and Hard Math tasks.

The electrodermal activity (EDA) circuit and its resistance-reconstruction equations, which follow Poh *et al.*[1], are given in the main text (Fig. 4b and Methods). The calculated response of the resistor–capacitor test network and the comparison with the LCR meter are in main-text Fig. 3e to h.

Section S11 gives the full multi-panel characterization figures, the per-setting capacitance table and the complete JSON listing; the main-text figures show a condensed view of the same data.

#### S1.2 Evidence mapping and interpretation

Table S1 maps the experiments to supporting records.

**Table S1.** Supporting-evidence map.

| Topic | Supporting evidence |
| --- | --- |
| Hardware implementation | Iontophoresis, current-readback, and power-management schematic excerpts. |
| Iontophoresis driver characterization | DMM current sweeps, telemetry comparison, and analysis notebook for main-text Fig. 5b,c and Supplementary Fig. S22. |
| EDA resistance characterization | Recorded EDA data, DMM/LCR references, workbook, and calibration/validation notebook. |
| Capacitive sensing characterization | FDC1004/LCR capacitance workbook and executed analysis notebook supporting main-text Fig. 4e,f, Supplementary Fig. S21 and Supplementary Table S6. |
| Electrochemical characterization | CV/SWV workbook and notebook; EIS recordings, LCR references, and notebook. |
| Laboratory dopamine sensing | Mentaid v2 and PalmSens PBS/dopamine SWV recordings, concentration-series data, instrument-specific exports, and analysis notebook supporting main-text Fig. 7b to d and Supplementary Fig. S24. |
| Concurrent system operation | Three original full-load sessions, scheduler reports, extracted data, and notebook. |
| Battery-input regulation | Voltage/current sweep, five PPG recordings, metadata, and analysis notebook. |
| Power consumption | Three PPK2-powered runs, 1-kHz current traces, scheduler records, and executed power/energy analysis notebook. |
| Human-participant feasibility | Mentaid and Shimmer EDA/PPG recordings from CPT, Easy Math, and Hard Math, with three corresponding analysis notebooks. |

Sample-count rates and nominal timestamps do not independently establish instantaneous timing or zero sample loss. Scheduler success differs from dispatch timing, and device telemetry is not an external measurement.

### S2 Supporting Hardware Implementation

#### S2.1 Iontophoresis driver and current-readback circuitry

Figure S1 shows the iontophoresis driver. The nominal 18 V rail feeds an S-102T current-regulating diode (CR1); an emitter-degenerated MMBT2222A (Q4), biased by `ION_VBJT`, controls the load between `R_STIM_P` and `R_STIM_N`. Emitter resistor R56 is 1 kΩ.

A 49.9 Ω shunt and INA190A2 amplifier (U11) provide the separate `ION_TO_CURRENT` telemetry path, distinct from current limiting and control. The boost converter and AD5593R interface are shown elsewhere.

The INA190A2 gain of $50\,\mathrm{V\,V^{-1}}$ gives $2.495\,\mathrm{V\,mA^{-1}}$ sensitivity, placing the 2.5 V AD5593R ADC ceiling at approximately 1.002 mA. For 3.3 kΩ and 10 kΩ loads, readback saturated at $V_B = 1.650\,\mathrm{V}$; the independent 1.11 mA plateau is not an ADC-resolved value. Telemetry-error analysis therefore uses only $0.625\,\mathrm{V} \leq V_B \leq 1.625\,\mathrm{V}$.

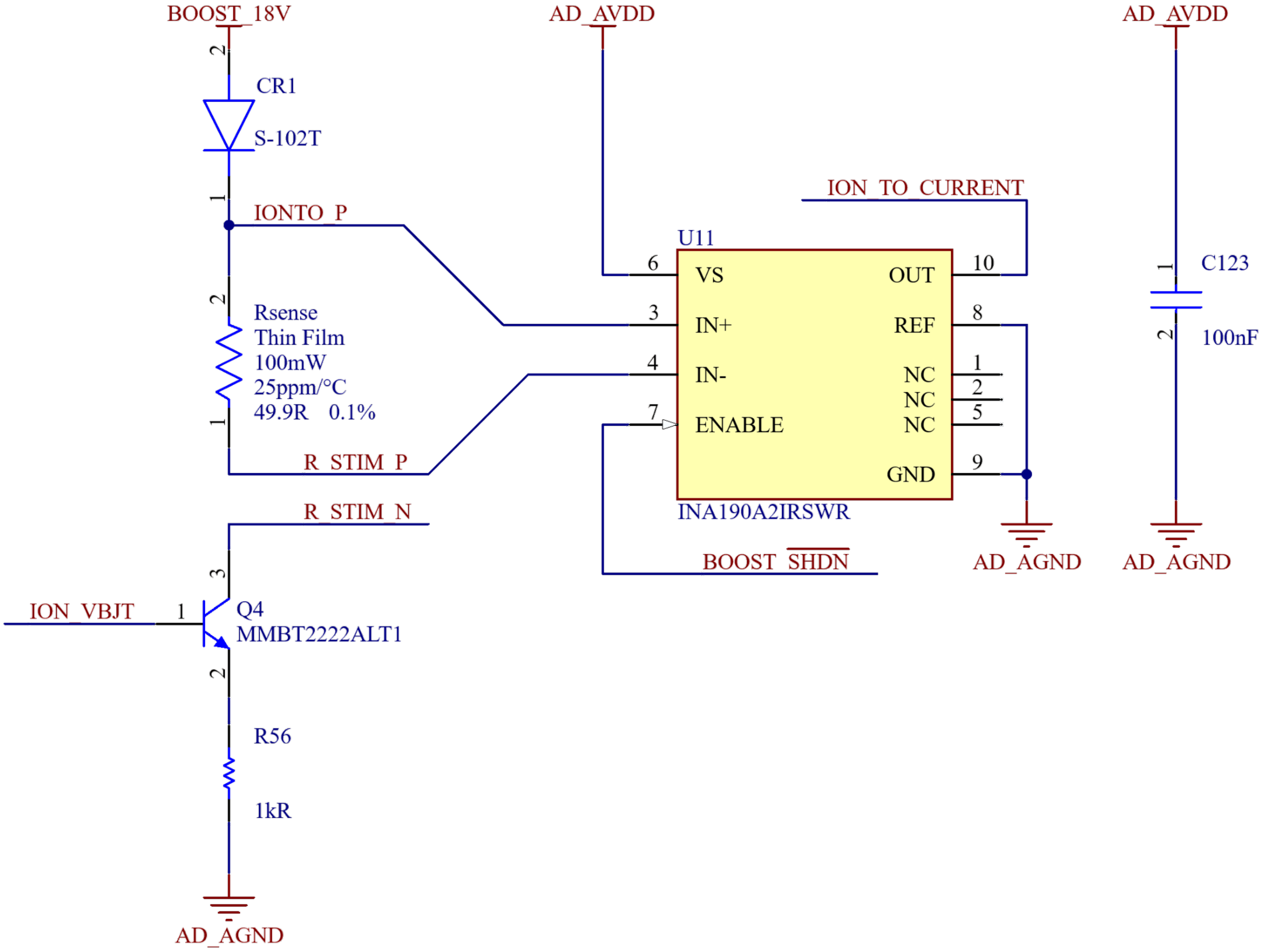


**Figure S1.** Iontophoresis driver (S-102T, Q4, R56) and separate 49.9 Ω/INA190A2 readback. The load connects between `R_STIM_P` and `R_STIM_N`; the boost stage is shown separately.

#### S2.2 Power distribution and regulation circuitry

The core distributes battery/USB power through a nominal 3.6 V bus to separate 3.3 V regulators, with an enabled 18 V iontophoresis stage. The PPG expansion card's 5 V supply is outside this core network.

**Battery charging and power-path management.** Figure S2 shows the BQ24075 charger/power path (U2). USB-derived `nRF_VBUS` and cell `BAT_IN` feed the managed `VBAT` rail. The assembled circuit has 3 kΩ ISET and 7.5 kΩ ILIM resistors, charge/power-good indication, and SYSOFF control; charging performance was not characterized.

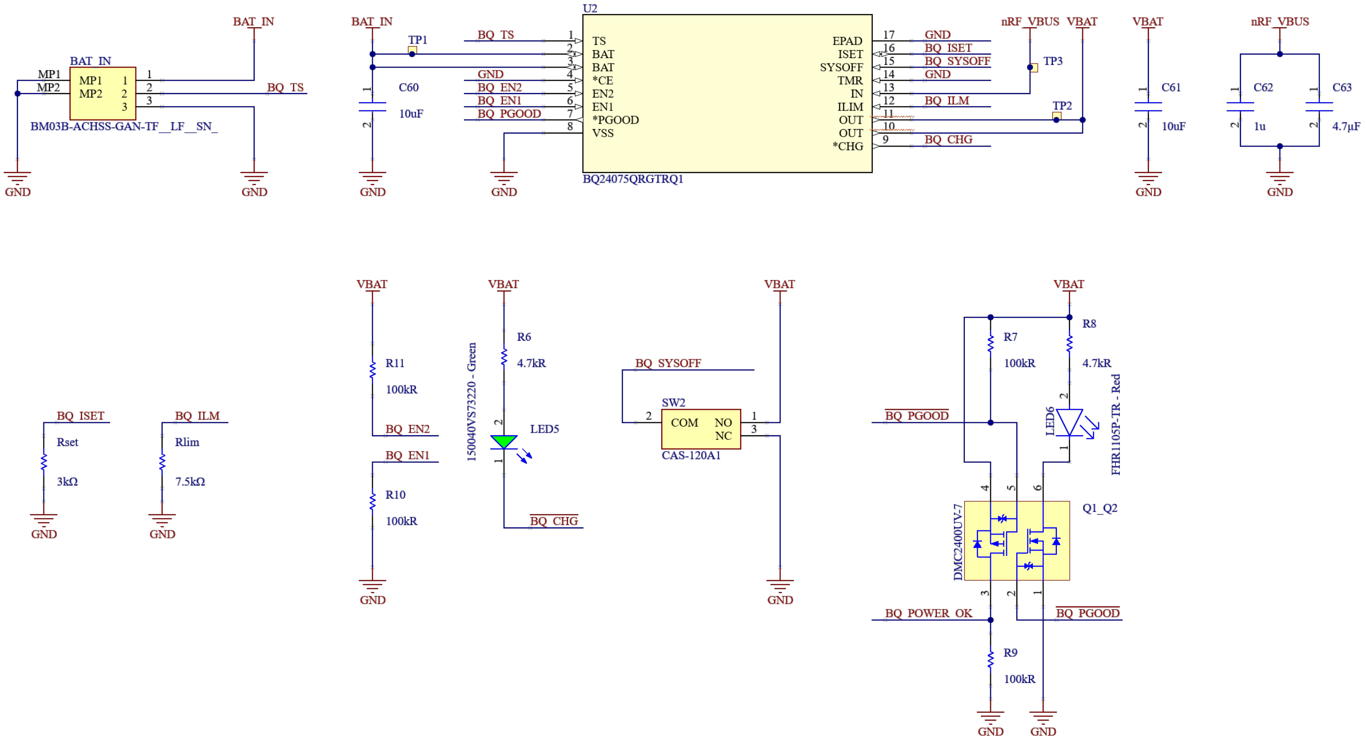


**Figure S2.** BQ24075 USB/battery power path and `VBAT` rail, with charge/input-current programming, SYSOFF, and status circuitry. USB connector protection is omitted.

**Primary 3.6 V distribution rail.** The TPSM82810 buck in Fig. S3 generates `VDD_3V6` from `VBAT`. Its feedback, startup, power-good and `EN_BUCK_CNV` control circuitry are shown. Regulation versus input voltage is measured in Section S7.

**Dedicated analog and digital supplies.** The bus feeds an LT3042 analog regulator (`AVDD_3V3`; Fig. S4) and a TPS7A2033 digital regulator (`DVDD_3V3`; Fig. S5). Separate regulation does not provide galvanic isolation; both share the upstream bus.

**Switchable microSD supply.** Figure S6 shows the TLV75533 microSD regulator supplying `MMC_VDD`. Firmware drives `MMC_POWER_EN`; a 100 kΩ pull-down defines its disabled state. Filesystem access must still be coordinated during supply transitions.

**Iontophoresis high-voltage supply.** The battery-side TPS61046 boost stage (Fig. S7) uses a 10 µH inductor, feedback divider, and decoupling to generate nominal 18 V `BOOST_18V`, controlled by `BOOST_SHDN`. It bypasses `VDD_3V6` but shares `VBAT`.

These are nominal design voltages. Section S7 measures regulation under the PPG-active workload; full-load voltage behaviour remains uncharacterized.

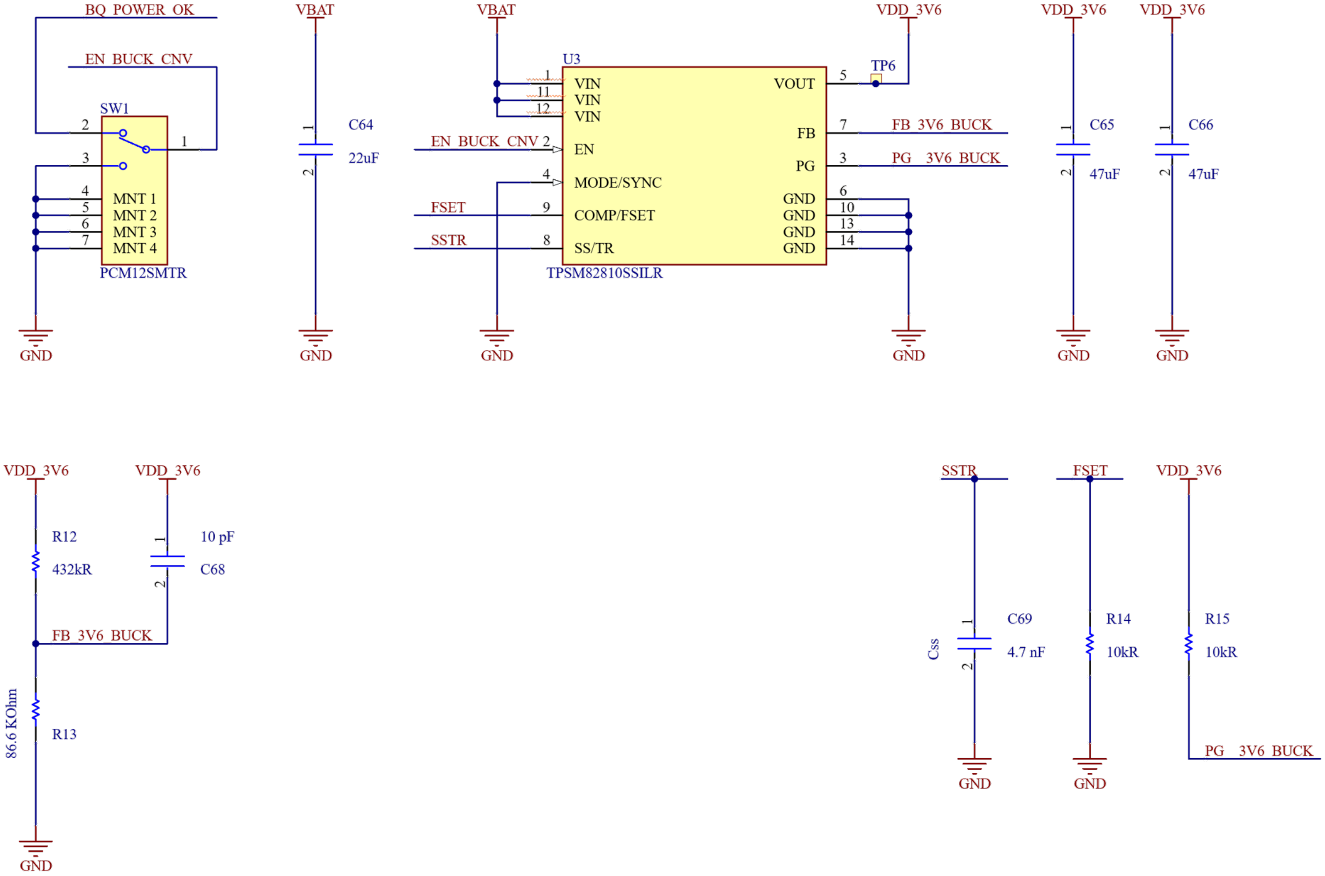


**Figure S3.** TPSM82810 buck generating `VDD_3V6` from `VBAT`, including enable, feedback, startup, power-good, and decoupling.

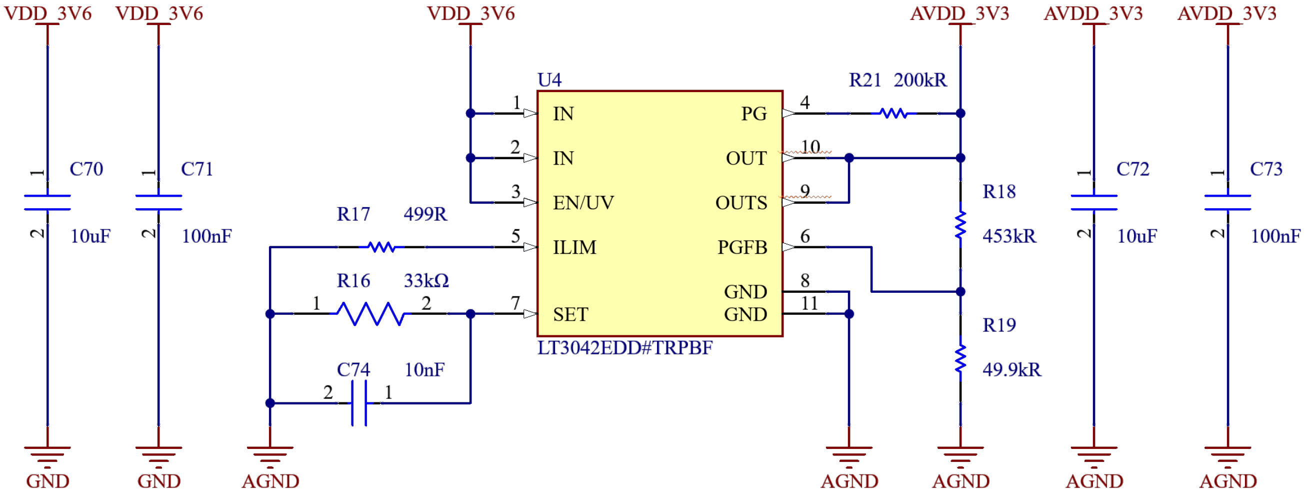


**Figure S4.** LT3042 `AVDD_3V3` analog supply, showing SET/current-limit, power-good, and decoupling circuitry.

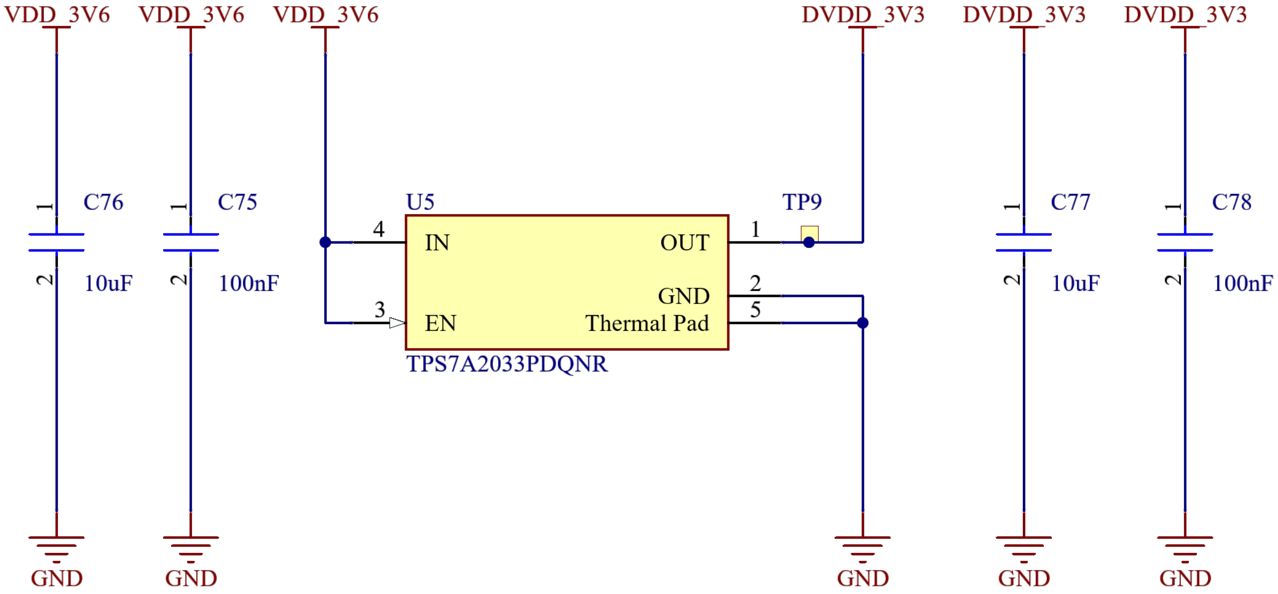


**Figure S5.** TPS7A2033 digital regulator: `VDD_3V6` to `DVDD_3V3`; TP9 is a test point.

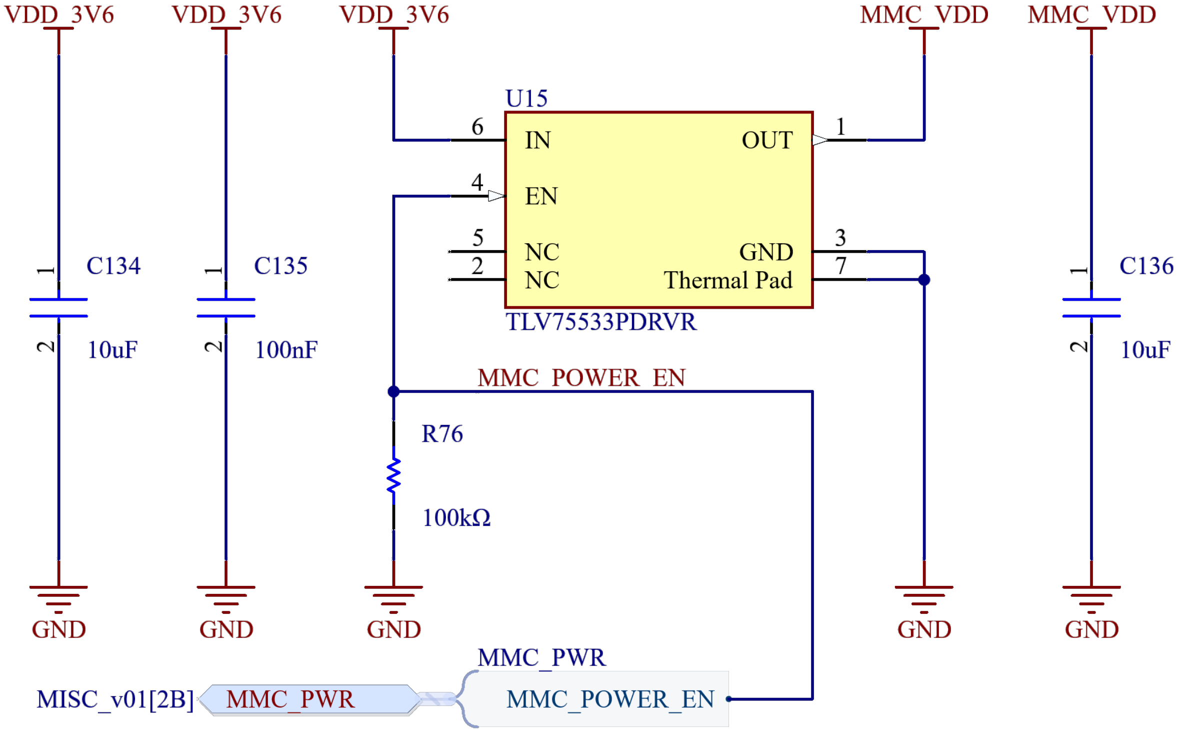


**Figure S6.** TLV75533 microSD `MMC_VDD` supply with `MMC_POWER_EN` and R76 pull-down.

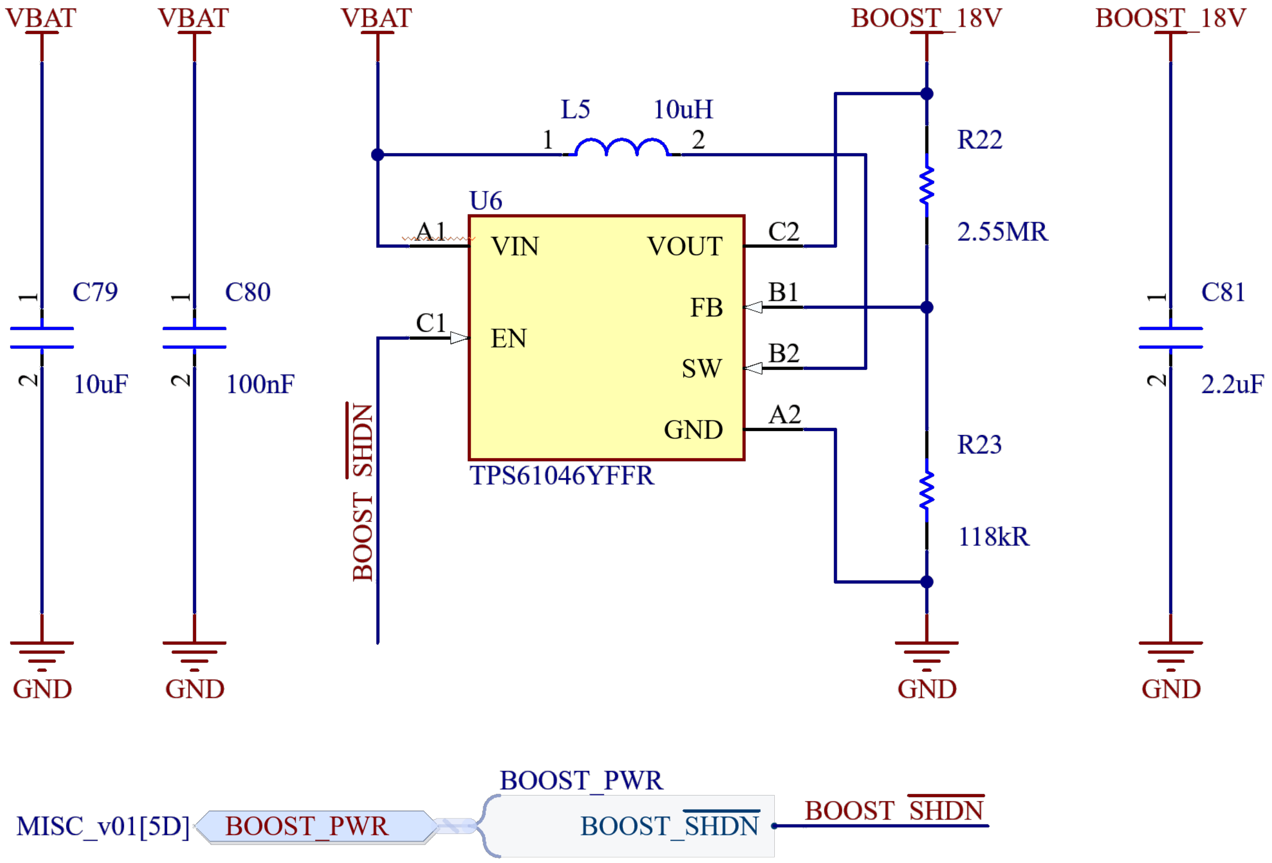


**Figure S7.** Battery-fed TPS61046 nominal 18 V `BOOST_18V` supply with 10 µH inductor and `BOOST_SHDN` enable; see Fig. S1 for the stimulation driver.

### S3 Supporting Iontophoresis Current-Driver Characterization

#### S3.1 Measurement setup and reference-current sweeps

The driver was tested with 3.3 kΩ, 10 kΩ and 47 kΩ loads while a Keysight 34470A DMM measured current in series. Data also include 49.9 Ω/INA190A2 telemetry. External readings, not telemetry, generate the transfer plot in main-text Fig. 5b and the transfer and transconductance plots in Supplementary Fig. S22; resistive tests do not reproduce a skin–electrode interface.

#### S3.2 Current-readback headroom and selected-interval comparison

External current plateaued near 1.11 mA for 3.3 kΩ and 10 kΩ, and near 0.369 mA for 47 kΩ owing to voltage compliance. The $50\,\mathrm{V\,V^{-1}}$ gain and 49.9 Ω shunt give $2.495\,\mathrm{V\,mA^{-1}}$ sensitivity; the 2.5 V ADC ceiling corresponds to approximately 1.002 mA. Readback saturated at $V_B = 1.650\,\mathrm{V}$ for the two smaller loads despite continued externally measured current.

Telemetry was evaluated only over $0.625\,\mathrm{V} \leq V_B \leq 1.625\,\mathrm{V}$: 41 points per load (123 total), with median and mean absolute relative errors of 0.060 % and 0.106 %. Of these, 118/123 were within $\pm 0.5\,\%$. Accuracy at the 1.11 mA plateau is not established; primary plots are in main-text Fig. 5b,c and Supplementary Fig. S22.

#### S3.3 Supporting experimental data and analysis notebook

Workbook `data/Iontophoresis_Experiment.xlsx` (`Iontophoresis_Test_2`) records bias, DMM current, telemetry, and derived values. Executed `analysis/ionto_plots_v2.ipynb` generates Supplementary Fig. S22; the same data are plotted in main-text Fig. 5b,c. These records are under `Experiments/Iontophoresis_Experiment/`.

### S4 Supporting EDA Resistance Characterization

#### S4.1 Measurement acquisition and reference values

EDA characterization used battery-powered acquisition at 10 Hz. For each load, the first 25 readings were discarded and 1000 retained. Nineteen measurements over approximately 10 kΩ–3 MΩ formed 13 calibration points; 15 separate loads were reserved for validation. Keysight 34470A reference resistances for the calibration set were cross-checked at 20 Hz with an E4980AL LCR meter.

#### S4.2 Calibration analysis and interpretation of voltage dispersion

Reconstruction used an effective-zero offset of 0.1 mV and measured 499.942 kΩ reference. A fourth-order polynomial fitted to 13 points was applied unchanged to the 15-point validation set. Logged-voltage standard deviations of 0.065 mV to 0.099 mV describe dispersion, not raw ADC resolution or input-referred noise. Main-text Fig. 4c presents the resistance errors.

#### S4.3 Supporting experimental data and analysis notebook

Under `Experiments/EDA_Experiment/`, workbook `data/EDA_Calibration_RawData_20230319.xlsx` contains `OFFSET_GAIN`, `RES_SWEEP_RAW`, `RES_SWEEP_RAW_VLDTN`, and `EDA_0317`. Notebook `analysis/EDA_Calibration_v3.ipynb` documents correction, independent validation, and generation of Supplementary Fig. S23 (main-text Fig. 4c shows the validation set).

### S5 Supporting Electrochemical Characterization

#### S5.1 CV and SWV comparison: settings and analysis records

CV and SWV compared Mentaid v2 with an AD5941 evaluation board using the same 9.83 kΩ load. Each USB-powered platform was power-cycled before five runs per modality; their calibration resistors were 200 Ω and 10 kΩ, respectively. CV used −1 V to 1 V with 400 positions. SWV used 0 mV to 920 mV, 10 Hz, 100 mV amplitude, 20 mV increments, and 158 valid positions. The main-text Methods give the timing parameters.

Under `Experiments/CV_SWV_Experiment/`, `data/CV_SWV.xlsx` contains CV (`20260314_CVM`) and SWV (`20260314_SWV`) data. Executed `analysis/CV_SWV.ipynb` reproduces Supplementary Figs. S18 and S19; main-text Fig. 3b to d is drawn from the same data. The evaluation board is a comparison baseline, not a calibrated absolute-current reference; near-zero-current percentage deviations require caution.

#### S5.2 EIS-only acquisition and data verification

The EIS-only study comprised 15 sweeps of the assembled $R_2 + (R_1 \parallel C_1)$ network in three five-run batches: 61 logarithmic frequencies over 1 kHz to 100 kHz, 15 mV peak-to-peak excitation, zero DC bias, and 200 Ω calibration resistance. BLE was disabled and results recorded to NOR flash. Following a programmed 30 s startup delay, each scheduler cycle began recording and EIS at local $t = 0$ and stopped recording at 60 s.

All sessions S000069–S000083 contained complete sweeps (915 complex-impedance points total); raw binaries, metadata, CSVs, and validation reports were retained. Scheduler reports SCHED_000011–SCHED_000025 showed 45/45 successful actions. The real and imaginary column pairs of the workbook were checked against the recordings.

#### S5.3 Batch-level repeatability and LCR comparison

Table S2 reports per-batch magnitude deviation from the five-run frequency-specific mean, phase standard deviation, and LCR magnitude error. These differ from the pooled 15-run statistics in the main text.

**Table S2.** EIS-only batch diagnostics. Each batch contains five 61-point sweeps. The LCR error is the mean absolute magnitude error over 14 reference frequencies after complex-impedance interpolation.

| Batch | Sessions | Median abs. repeat. (%) | Median phase SD (°) | Mean abs. LCR mag. error (%) |
|---|---|---:|---:|---:|
| 1 | S000069–S000073 | 0.0326 | 0.0150 | 2.3661 |
| 2 | S000074–S000078 | 0.0208 | 0.0108 | 2.4072 |
| 3 | S000079–S000083 | 0.0010 | 0.0003 | 2.4498 |

The Keysight E4980AL reference comprised 14 frequencies at 5.3 mV RMS. Each sweep's real and imaginary impedances were interpolated separately in logarithmic frequency. The measured LCR data, not the calculated network model, defined the reference. No smoothing or outlier removal was applied. The results concern one board and fixture without de-embedding or cross-device replication.

#### S5.4 Supporting evidence

`Experiments/EIS_Experiment/data/` contains `Mentaid_EIS.xlsx`, `E4980AL_EIS.xlsx`, and three five-session `round_1/`–`round_3/` raw/extracted folders. Executed `analysis/EIS_Analysis.ipynb` generates plots; `reference/` contains firmware configuration and `logs/` build/DFU/console logs. These 15 EIS-only sweeps also serve as the comparison baseline in Section S6, not additional independent replicates.

#### S5.5 Laboratory electrochemical sensing validation

Two separate screen-printed electrode (SPE) sensors, each containing gold working and counter electrodes and an Ag/AgCl reference electrode, were used for dopamine square-wave voltammetry (SWV) measurements in phosphate-buffered saline (PBS) with Mentaid v2 and PalmSens potentiostats, respectively. The two systems acquired measurements separately, at approximately the same time, using solutions prepared at approximately the same time. For the Mentaid v2 concentration series, starting with 50 $\mu$L of PBS, dopamine stock solutions were added sequentially without replacement: 0.5/5 $\mu$L of 100 nM, 0.5/5 $\mu$L of 10 $\mu$M, and 0.56/6.2 $\mu$L of 1 mM dopamine stock, targeting nominal 1/10/100 nM and 1/10/100 $\mu$M concentrations.

Mentaid's triggered, low-to-high AD5941 SWV used −200 to +500 mV, 2.5 mV steps, 20 mV amplitude, 25 Hz, 18 ms sampling delay, 8 s stabilization, 1.3 V zero bias, and 100 kΩ LPTIA. Differential current was upper minus lower pulse current.

Files `S000001_G00.csv`–`S000007_G00.csv` cover PBS through 100 $\mu$M. Reset-based segmentation retained 39 complete 280-point scans (PBS: 5; dopamine: 9/4/4/5/5/7), excluding two incomplete 229-point scans. PalmSens indices 22–35 and 37–41 provided 19 measurements (36 omitted), exported as seven paired-column `P*.csv` files.

Each instrument’s mean PBS curve was subtracted separately; peak current was the maximum over 20–100 mV on its unshifted analysis axis. Replicate peaks were summarized as mean $\pm$ sample SD, without smoothing or current scaling. For overlays only, the nominal Mentaid potential axis was shifted $-22.5$ mV (20 mV amplitude plus one step); measured currents and peak statistics were unchanged. Data and plots are in `data/` and `analysis/dopamine_test.ipynb`.

### S6 Concurrent Multimodal System Operation

#### S6.1 Experimental sequence

Three USB-powered, power-cycled, 10 min full-load executions combined 200 Hz EDA and MAX30102 red/infrared PPG acquisition, mobile BLE control, scheduled iontophoresis, AD5941 EIS, and NOR-to-microSD recording. The EDA channel was uncalibrated and PPG was measured in ambient conditions; this experiment assessed system coordination rather than physiological accuracy. Figure S8 shows the sequence derived from scheduler records. Iontophoresis was programmed for 500 µA over two 30 s intervals starting at 120 s and 360 s, using an isolated dummy load; redundant STOP commands followed at 155 s and 395 s. Four 61-point EIS sweeps (1 kHz to 100 kHz; 15 mV peak-to-peak; zero DC bias) were triggered at 240 s, 300 s, 480 s and 540 s. EDA and PPG stopped at 600 s, followed by recording STOP at 602 s. EIS was not performed during active iontophoresis.

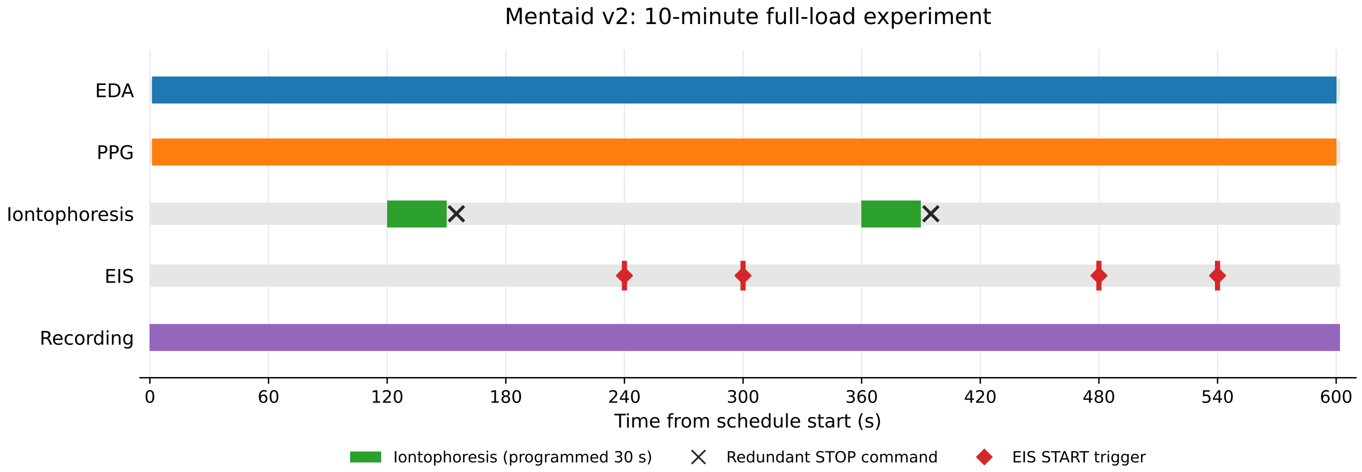


**Figure S8.** Full-load execution timeline based on median scheduler-dispatch times for three runs. Iontophoresis bars indicate programmed duration, crosses denote redundant STOP commands, and EIS markers indicate sweep triggers rather than measured acquisition durations.

#### S6.2 Scheduler and acquisition integrity

All 42 scheduler actions passed. Excluding the sequential startup actions, median dispatch lateness was 0 ms (maximum 3 ms). Recording finalization required $41.842 \pm 0.194$ s (mean $\pm$ sample standard deviation, $n = 3$). Table S3 summarizes the complete recorded groups; binary files, metadata, CSV counts, and validation reports were consistent.

**Table S3.** Stored records and scheduler results across three USB-powered full-load executions. Iontophoresis values are status records; each EIS sweep contains 61 points.

| Session | EDA | PPG | Ionto. status | EIS points | Events PASS |
|---|---:|---:|---:|---:|---:|
| S000001 | 119,090 | 120,047 | 114 | 244 | 14/14 |
| S000002 | 119,096 | 120,070 | 114 | 244 | 14/14 |
| S000003 | 119,103 | 120,064 | 114 | 244 | 14/14 |
| Total | 357,289 | 360,181 | 342 | 732 | 42/42 |

Count-based effective acquisition rates were $198.8605 \pm 0.0116$ Hz for EDA and $200.4723 \pm 0.0059$ Hz for PPG ($n = 3$). Because exported time coordinates are reconstructed from nominal intervals, these estimates cannot establish per-sample jitter or zero sample loss. Exploratory EDA distribution/spectral analysis excluded the first 21 samples per run (nominally 105 ms); acquisition-rate calculations retained all samples. Repeatable spectral peaks near 20/60 Hz (EDA) and 40/80 Hz (PPG) were observed, but their origin was not determined. Detailed distributions and spectra are not shown.

#### S6.3 Iontophoresis current telemetry

Six stimulation bursts each produced 56 active 2 Hz status records and a final zero-current record. The per-burst mean device-reported current was 500.455 µA to 501.402 µA, with sample standard deviations of 0.279 µA to 0.368 µA (Fig. S9); the largest absolute deviation from the 500 µA command was 0.494 %. These are *on-board telemetry* measurements, not independent delivered-current or high-frequency ripple measurements.

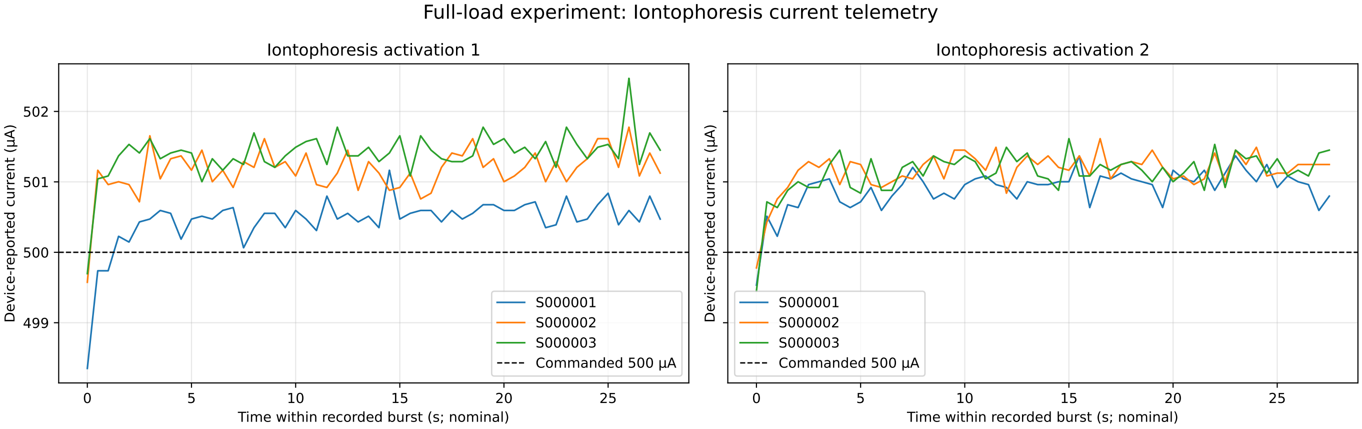


**Figure S9.** Device-reported current during the first and second iontophoresis activations in each session. The dashed line is the commanded 500 µA; recorded-burst times are nominal.

#### S6.4 EIS under concurrent operation

The 12 full-load EIS sweeps were compared directly at all 61 frequencies with 15 EIS-only Mentaid v2 sweeps from the unchanged $R_2 + (R_1 \parallel C_1)$ breadboard and wiring. Relative to the EIS-only group mean, the median, mean, and maximum absolute full-load mean-magnitude differences were 0.0749 %, 0.3613 %, and 3.2687 %; the mean absolute phase difference was 0.300° (Fig. S10). The EIS-only dataset serves as a same-device baseline, not a noiseless reference.

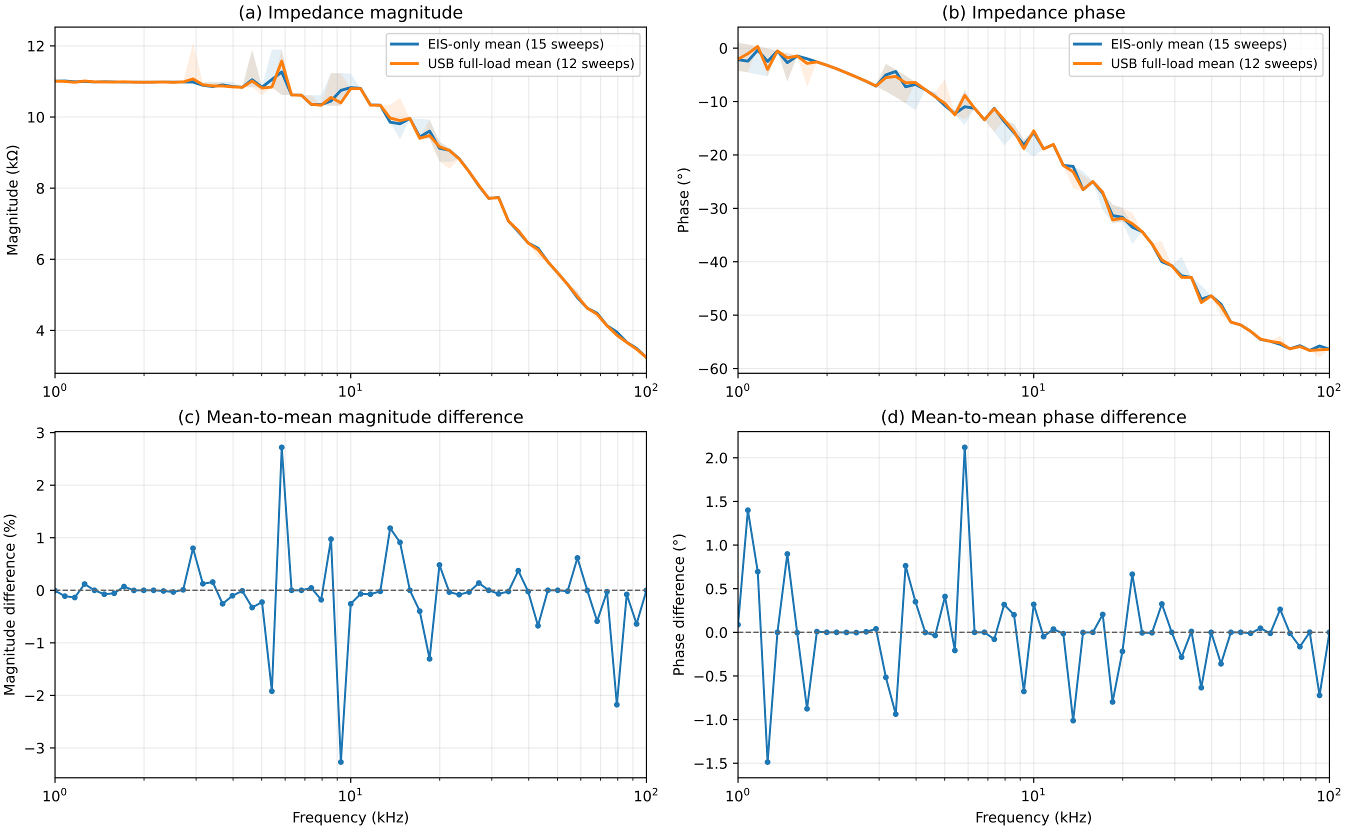


**Figure S10.** EIS-only (15 sweeps) and full-load (12 sweeps) impedance: (a) magnitude, (b) phase, (c) signed group-mean magnitude difference relative to EIS-only, and (d) group-mean phase difference. Shading represents minimum–maximum sweep ranges.

Both conditions were also compared with the Keysight E4980AL reference at 14 frequencies (5.3 mV RMS). Each sweep's real and imaginary impedances were interpolated separately in logarithmic frequency before computing magnitude and phase errors. Table S4 and Fig. S11 show comparable LCR-referenced performance: the full-load median absolute magnitude error was 2.0629 % versus 2.1341 % for EIS-only; mean absolute phase errors were 0.7840° and 0.7373°, respectively. The findings support preserved EIS performance during concurrent sensing and recording, not the absence of interference under all conditions.

**Table S4.** LCR-referenced EIS errors at 14 frequencies (Keysight E4980AL, 5.3 mV RMS).

| Condition | Sweeps | Med. abs. mag. (%) | Mean abs. mag. (%) | Mean abs. phase (°) |
| --- | ---: | ---: | ---: | ---: |
| EIS-only | 15 | 2.1341 | 2.4077 | 0.7373 |
| Full-load | 12 | 2.0629 | 2.3763 | 0.7840 |

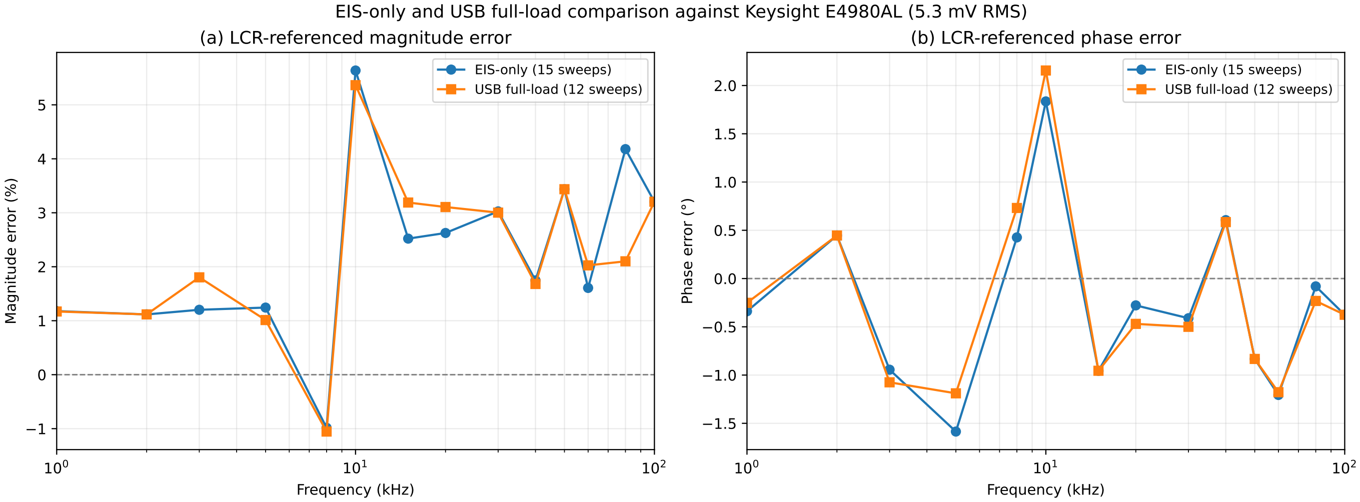


**Figure S11.** LCR-referenced signed (a) magnitude and (b) phase errors for the EIS-only and full-load datasets at 14 reference frequencies.

##### S6.5 Supporting evidence

USB-run records are under `Experiments/FullLoad_EDA_PPG_EIS_Ionto_600s_1x_R3/`: `reference/` (schedule), `data/raw/` (binary/metadata), `data/extracted/` (CSV/validation), `data/comparison/` (EIS/LCR), `analysis/` (notebook/figures), `logs/` (build/DFU/console). The `analysis/FullLoad_EDA_PPG_EIS_Ionto_600s_1x_R3.ipynb` notebook compares these with the three PPK2-powered runs under `Experiments/FullLoad_VBAT_PowerProfile/` for EIS/LCR and iontophoresis telemetry; Section S8 reports their power.

### S7 Battery-Input Voltage Regulation

#### S7.1 Voltage-sweep characterization

With PPG acquisition active, an external source supplied the battery-side input at 15 settings from 4.00 V to 3.30 V in 0.05 V steps. Measured `VBAT`, three supply rails, and source current were recorded; EDA and iontophoresis were inactive.

The 3.6 V rail held 3.599 V at 3.602 V input and subsequently tracked the declining input, consistent with buck-regulator dropout (Fig. S12). Both 3.3 V rails met the selected $\pm 1\,\%$ criterion at 3.500 V, but the analog rail failed it at 3.450 V. Thus, 3.5 V is a provisional minimum for this configuration, not a validated full-load limit; regulated 3.6 V expansion power may require greater headroom.

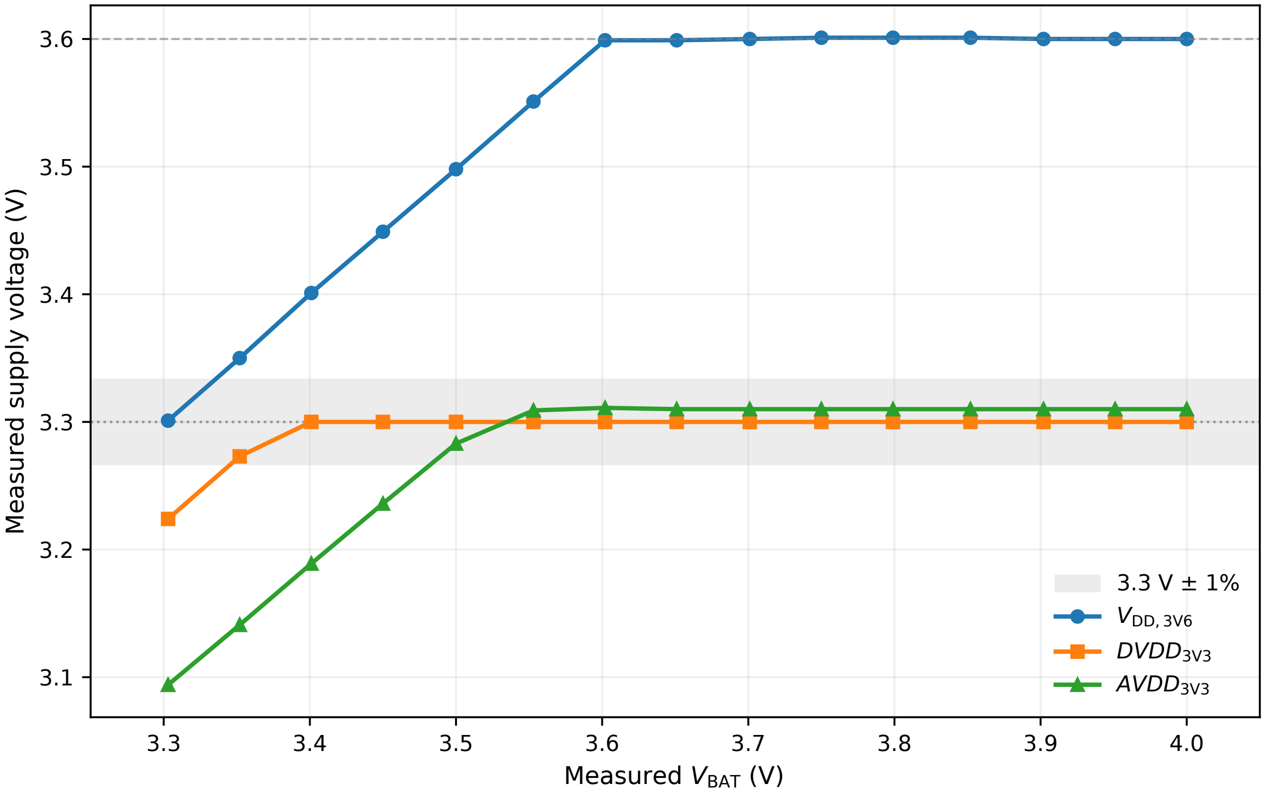


**Figure S12.** Measured supply rails versus battery-side input voltage. The shaded $\pm 1\,\%$ band about 3.3 V is a selected analysis criterion.

Source current increased from 10.82 mA at 4.000 V to 13.92 mA at 3.602 V, where calculated input power peaked near 50.1 mW (Fig. S13). A switching-mode transition near dropout is suspected, but neither waveforms nor converter output power were measured; efficiency cannot be inferred.

#### S7.2 PPG recording continuity

Five approximately 60 s open-air PPG recordings at programmed inputs of 4.0 V, 3.8 V, 3.6 V, 3.5 V and 3.3 V contained valid samples. Four sample-count/session-duration rates met a selected $\pm 0.5\,\%$ criterion around 200 Hz. At 3.3 V, the calculated rate was 198.03 Hz, with a 0.595 s recording-window discrepancy (Fig. S14); this does not establish sampling-clock drift or sample loss. Open-air recordings assess readout continuity, not physiological accuracy.

The measurement workbook, binary recordings, metadata, and analysis notebook are retained under `Experiments/VBATdrop_Experiment/`; the notebook also includes the PPG traces. Full-load regulation and actual battery-discharge behaviour were not evaluated.

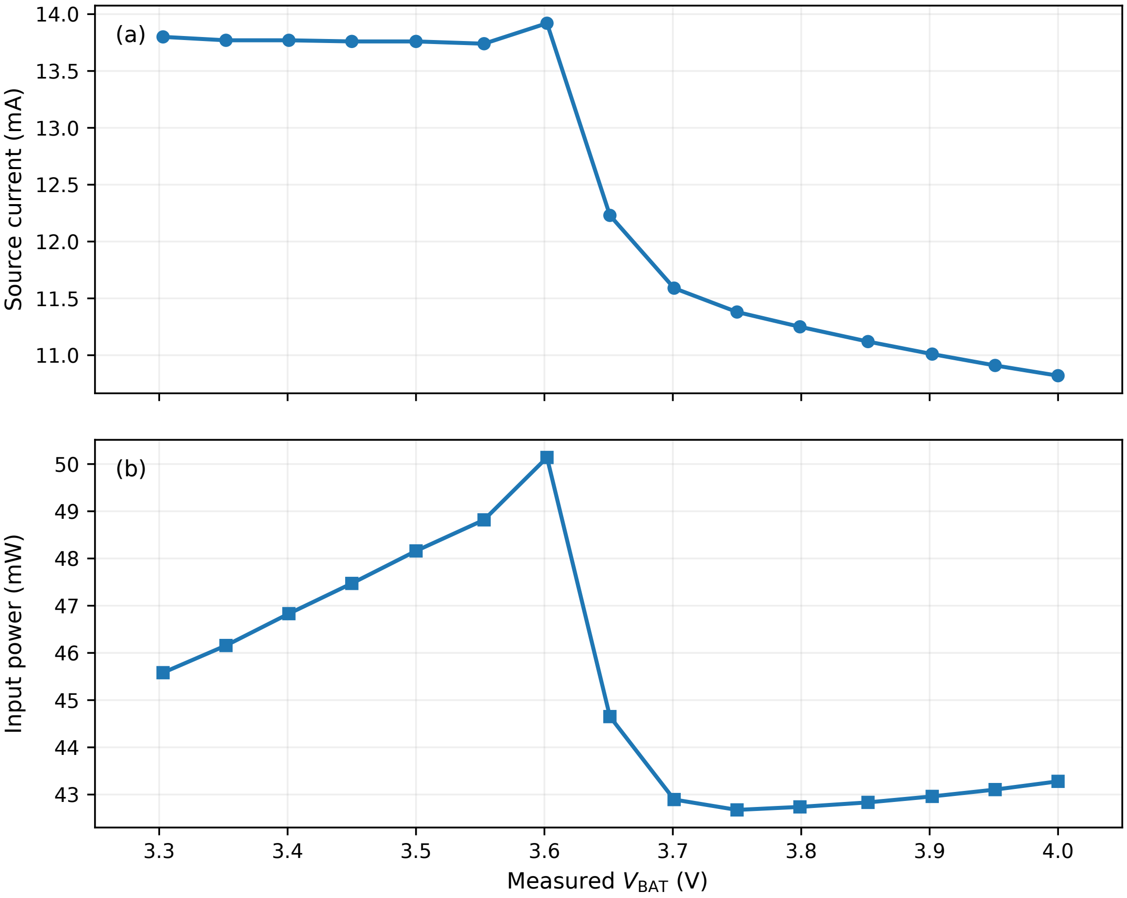


**Figure S13.** Source current (a) and calculated input power (b) during the voltage sweep.

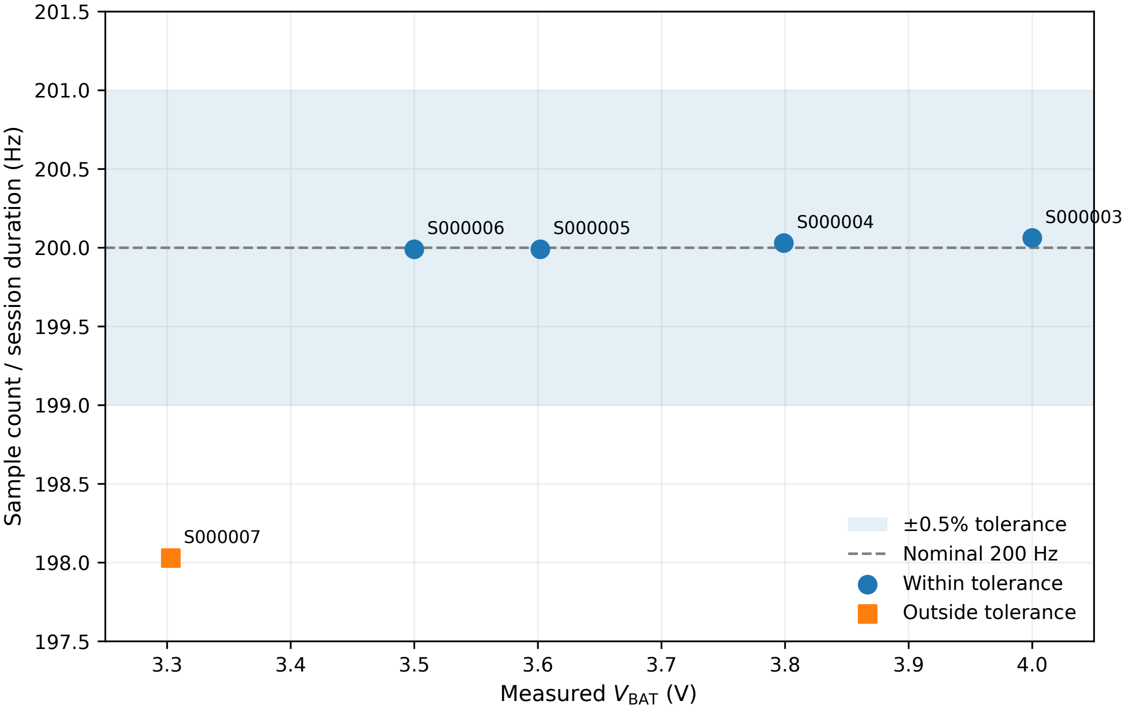


**Figure S14.** PPG sample-count/session-duration rate versus input voltage; shading denotes the selected ±0.5 % criterion.

### S8 Full-Load Power Consumption

The three battery-terminal-powered 600 s full-load experiments reported in the main-text section on concurrent operation used a Nordic Power Profiler Kit II in Source Meter mode at a programmed input of 4.000 V, with source current recorded at 1 kHz. The battery and device USB supply were disconnected. The recorded profiles were aligned to the schedule-start current transition, with approximately 1 s alignment resolution (Fig. S15). The scheduler reports confirmed all 42 actions across the three runs.

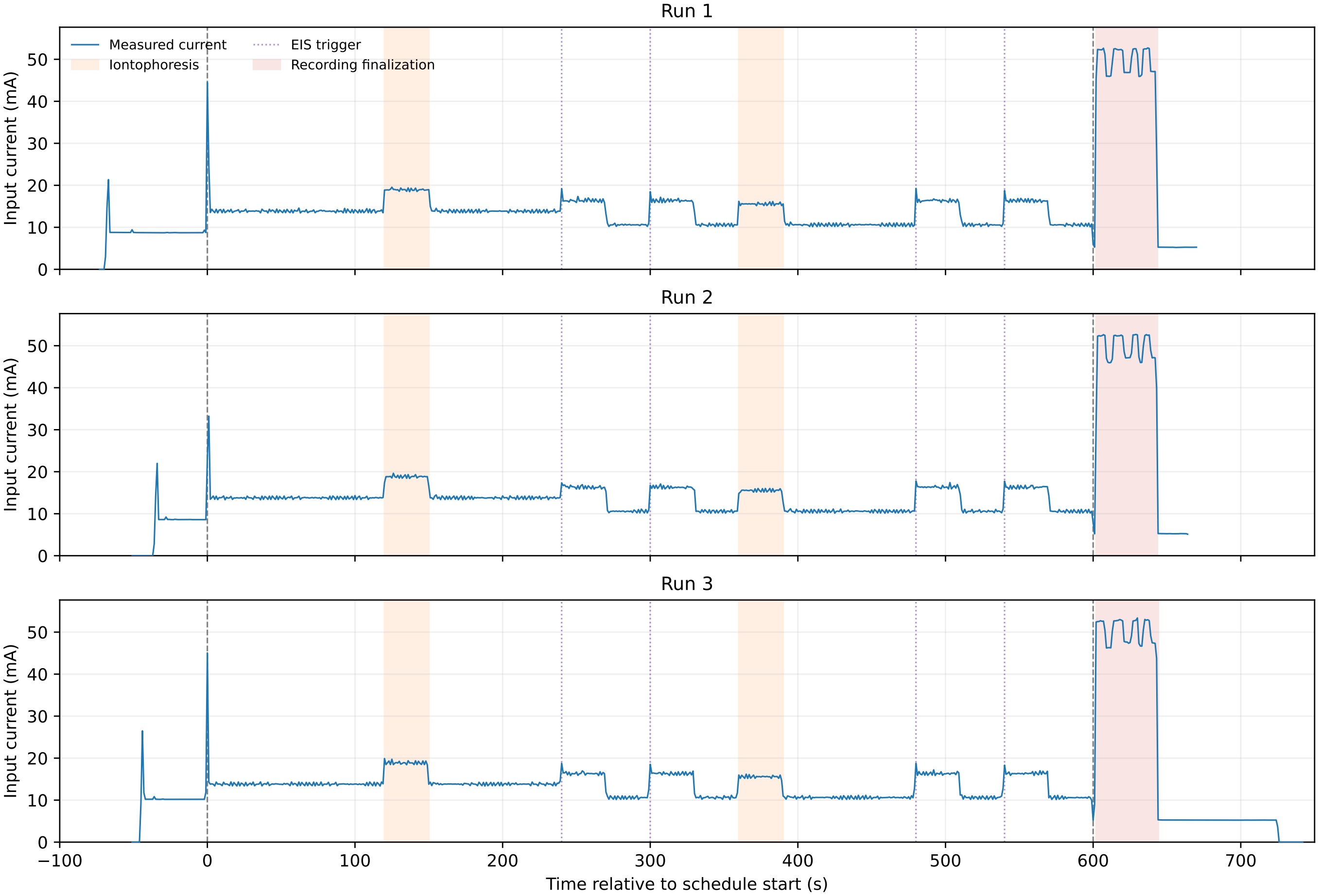


**Figure S15.** Battery-input current during three full-load experiments, aligned to schedule initiation ($t = 0$). Traces are displayed as 1 s means; scheduled iontophoresis, EIS, and subsequent recording finalization produce distinct current changes. The profiles include device-level activity rather than isolated subsystem currents.

At the programmed 4.000 V source setting, mean input power during the complete 600 s workload was $54.56 \pm 0.14$ mW ($n = 3$; mean $\pm$ sample standard deviation), corresponding to 32.74 J per run on average. Including recording finalization increased mean energy to 41.09 J. Table S5 reports representative operating-state power. For subsystem comparisons, background intervals after 300 s were used to avoid an unexplained early-schedule current offset; the complete-workload energy calculation retained that interval.

**Table S5.** Battery-input power during selected operating states ($n = 3$; mean $\pm$ sample standard deviation). Incremental values subtract the concurrent EDA/PPG background for iontophoresis and EIS only.

| Operating condition | Total power (mW) | Increment (mW) |
| --- | --- | --- |
| EDA/PPG background | $42.37 \pm 0.07$ | n.a. |
| Iontophoresis active | $62.29 \pm 0.12$ | $19.92 \pm 0.05$ |
| EIS active | $65.39 \pm 0.13$ | $23.02 \pm 0.12$ |
| Recording finalization | $198.92 \pm 1.09$ | n.a. |
| Full 600 s workload | $54.56 \pm 0.14$ | n.a. |

These are battery-input system-level measurements, not individual circuit power measurements. In particular, recording finalization occurs after EDA and PPG acquisition stops and is not background-subtracted. Power from any separately supplied peripheral is outside the measurement boundary. Original 1 kHz traces, scheduler records, and the executed `FullLoad_VBAT_PowerProfile_Analysis.ipynb` are kept with the records of the full-load experiment.

### S9 Data, Analysis, and Reproducibility

The records are organized under `Experiments/` by experiment, with configurations, raw recordings, extracted data, metadata, notebooks, figures, and execution logs. Section S1.2 maps results to records.

Iontophoresis: `Iontophoresis_Experiment/data/Iontophoresis_Experiment.xlsx` and `analysis/ionto_plots_v2.ipynb`. External current and on-board telemetry are treated separately (Section S3.2).

EDA: reference workbook and `analysis/EDA_Calibration_v3.ipynb` under `EDA_Experiment/`.

Capacitive sensing: The FDC1004 workbook is `FDC1004_Test/data/FDC1004_Test.xlsx`. The executed analysis notebook is `FDC1004_Test/analysis/fdc1004_plots_v3.ipynb`; these support main-text Fig. 4e,f and Supplementary Table S6.

CV/SWV: `CV_SWV_Experiment/` contains the workbook and executed notebook reproducing Supplementary Figs. S18 and S19.

Laboratory dopamine sensing: PBS and dopamine SWV recordings from Mentaid v2, PalmSens measurement exports, and `analysis/dopamine_test.ipynb` support main-text Fig. 7b to d and Supplementary Fig. S24. The concentration series and processing procedure are described in Section S5.5.

EIS: `EIS_Experiment/` preserves the 15 original sweeps, E4980AL reference, and notebook. Concurrent operation: `FullLoad_EDA_PPG_EIS_Ionto_600s_1x_R3/` contains the original three sessions, scheduler reports, and analysis. Battery regulation: `VBATdrop_Experiment/` contains the voltage/current sweep workbook, five PPG sessions, metadata, and `analysis/VBATdrop_Evidence_Analysis_R01.ipynb` with its figure exports. Separate PPK2 power evidence is under `FullLoad_VBAT_PowerProfile/`, including three source-current recordings, scheduler reports, and the executed `analysis/FullLoad_VBAT_PowerProfile_Analysis.ipynb` with Fig. S15.

Human-participant feasibility: `Human_Experiment/data/` contains the Mentaid CPT, Arithmetic tasks (Easy and Hard) palm EDA and finger PPG recordings (sessions S000001–S000003, each with G00/G01 files), the corresponding wrist EDA/PPG recordings (sessions S000050, S000051, and S000053), and the Shimmer exports `Shimmer_S4.csv`–`Shimmer_S6.csv`. The notebooks `Human_Experiment/analysis/CPT.ipynb`, `Human_Experiment/analysis/EasyMath.ipynb`, and `Human_Experiment/analysis/HardMath.ipynb` support main-text Fig. 8b, d and e, Supplementary Fig. S25 and Supplementary Figs. S16–S17. The wrist recordings are retained as supporting evidence but are not part of the displayed finger-to-finger comparisons.

### S10 Human-Participant Feasibility Validation

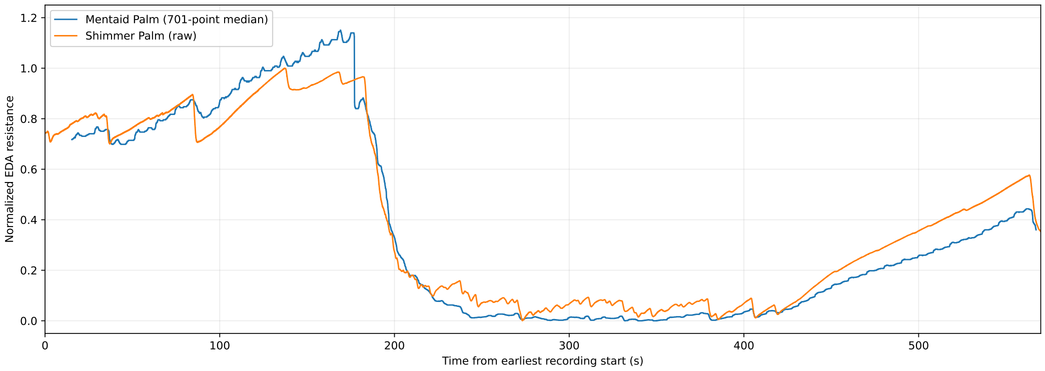


**(a)**

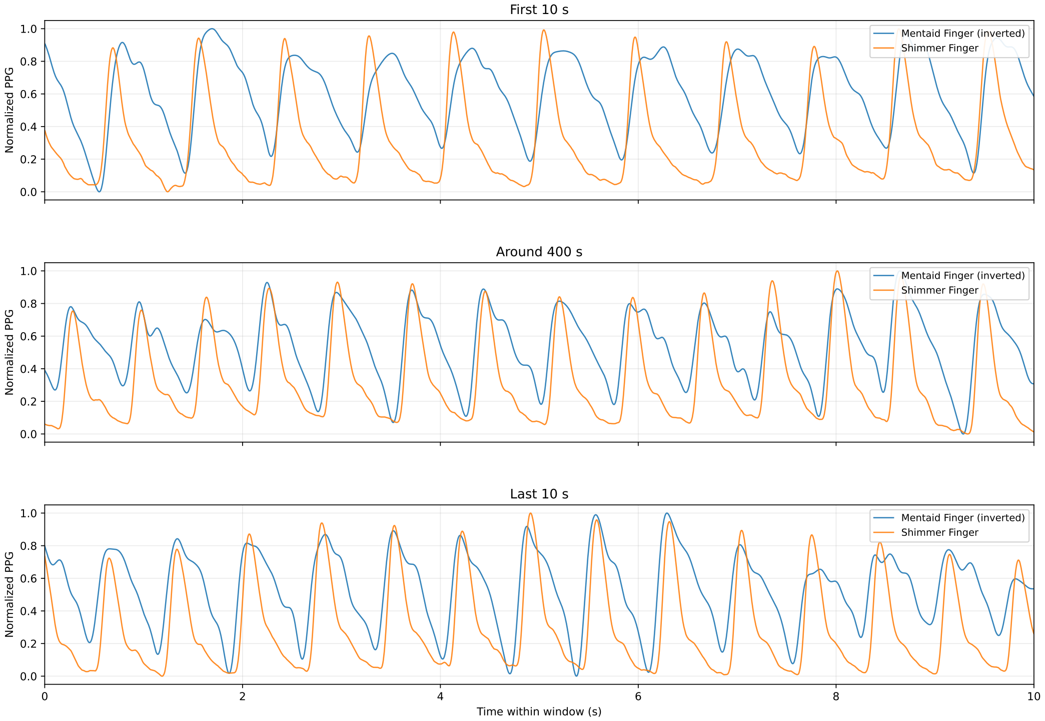


**(b)**

**Figure S16.** Single-participant comparison of Mentaid v2 and Shimmer during an easy arithmetic task. (a) Normalized palm EDA resistance across the recording. (b) Normalized finger PPG in three 10 s intervals (beginning, approximately 400 s, and end). Mentaid PPG polarity was inverted for display; no manual temporal alignment was applied.

The recordings from the easy and difficult arithmetic tasks provide supporting single-participant comparisons of Mentaid v2 palm electrodermal activity (EDA) resistance and finger photoplethysmography (PPG) against the corresponding Shimmer recordings. The acquisition and processing approaches are described in the main-text Methods (Human recordings). For EDA visualization, Mentaid resistance in both tasks was smoothed using a centred 701-sample moving median filter. The difficult arithmetic-task EDA signal was additionally processed using a fourth-order Butterworth low-pass filter with a 2 Hz cutoff, applied with forward–backward, zero-phase filtering; no additional digital low-pass filter or notch filter was applied to the easy arithmetic-task EDA signal, and no notch filter was applied to the difficult arithmetic-task EDA signal. Shimmer EDA data were retained as exported. The EDA traces were independently normalized, with visualization-only range adjustments applied to selected Mentaid recordings. The exact processing and normalization parameters are recorded in the corresponding analysis notebooks. For PPG, the selected Mentaid finger PPG signal was band-pass filtered (fourth-order Butterworth, 0.35–6 Hz, zero phase), and its polarity was inverted for display. Each 10 s PPG segment was independently min–max normalized. No manual inter-device time alignment was applied.

The two EDA platforms use different analog conditioning architectures. The manufacturer specifies a DC–15.9 Hz frequency range for the Shimmer GSR+ unit[2], whereas Mentaid v2 uses a separate ratiometric analog front end. The effective end-to-end frequency responses of the two measurement paths were not matched or experimentally established in these human-worn recordings. Hardware, electrode-interface, and processing differences may contribute to differences in the displayed waveform shapes; no particular cause was isolated by these

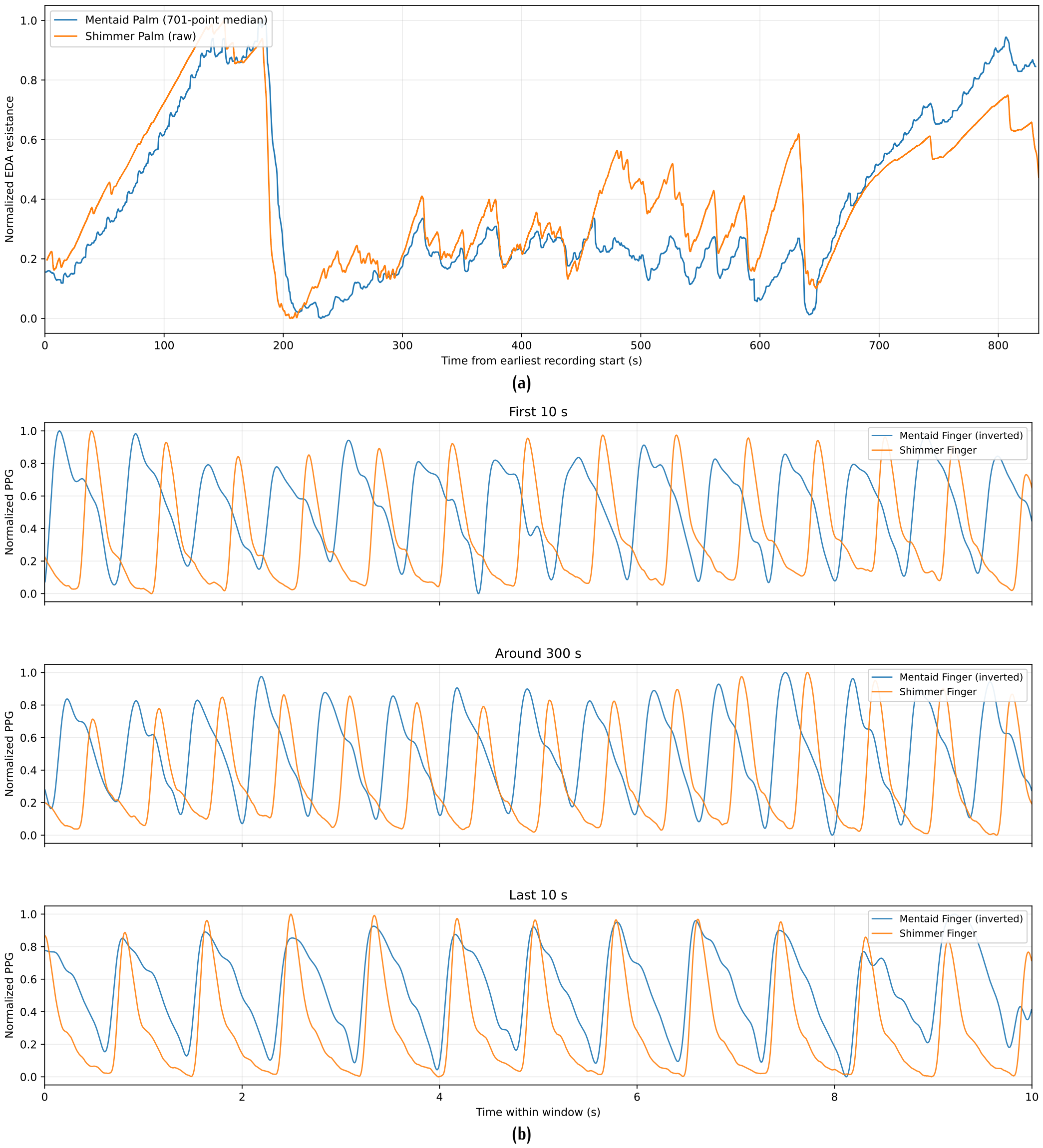


**Figure S17.** Single-participant comparison of Mentaid v2 and Shimmer during a difficult arithmetic task. (a) Normalized palm EDA resistance across the recording. (b) Normalized finger PPG in three 10 s intervals (beginning, approximately 300 s, and end). Mentaid PPG polarity was inverted for display; no manual temporal alignment was applied.

measurements.

For the easy arithmetic task, Figure S16(a) shows broad EDA resistance variations recorded by both platforms, including an initial increase, a pronounced subsequent decrease, and a later recovery. The corresponding PPG intervals in Fig. S16(b) show recurring pulse-related waveforms in both instruments, with differences in peak width and shape. The normalized overlays are qualitative and do not quantify absolute resistance agreement or pulse-level synchronization.

For the difficult arithmetic task, Figure S17(a) likewise shows corresponding broad EDA resistance changes, including an early increase, a rapid transition, and a sustained rise during the later recording. Figure S17(b) displays pulse-related PPG signals in the three selected 10 s intervals. As in the other tasks, waveform-shape differences may reflect sensor and acquisition-path characteristics; the independently normalized figures do not establish quantitative inter-device agreement or task-evoked physiological effects.

### S11 Additional Characterization Figures, Capacitance Table and Schema Listing

The figures in this section are the full multi-panel versions of the characterization results that the main text shows in condensed form (main-text Figs. 3 to 5, 7 and 8). Supplementary Table S6 gives the per-setting capacitance regression, and Supplementary Listing 1 gives the complete JSON schema excerpted in main-text Fig. 2d. Supplementary Fig. S26 shows photographs of the hardware and an assembly render.

**Table S6.** Per-CAPDAC linearity and in-sample offset-corrected mean absolute error (MAE). The reference-capacitance intervals are the ranges actually tested at each CAPDAC setting, rather than the specified input-conversion limits.

| Offset (pF) | Tested Range (pF) | Slope | $R^2$ | MAE (pF) |
| --- | --- | --- | --- | --- |
| 0 | 6.54 – 14.81 | 1.0189 | 0.99958 | 0.0636 |
| 18.75 | 6.54 – 32.31 | 1.0323 | 0.99997 | 0.2055 |
| 37.50 | 22.46 – 48.08 | 1.0217 | 0.99951 | 0.2215 |
| 56.25 | 47.04 – 75.31 | 1.0311 | 0.99995 | 0.2840 |
| 75.00 | 64.78 – 86.62 | 1.0322 | 0.99997 | 0.2106 |
| 93.75 | 83.56 – 101.48 | 1.0251 | 0.99999 | 0.1750 |

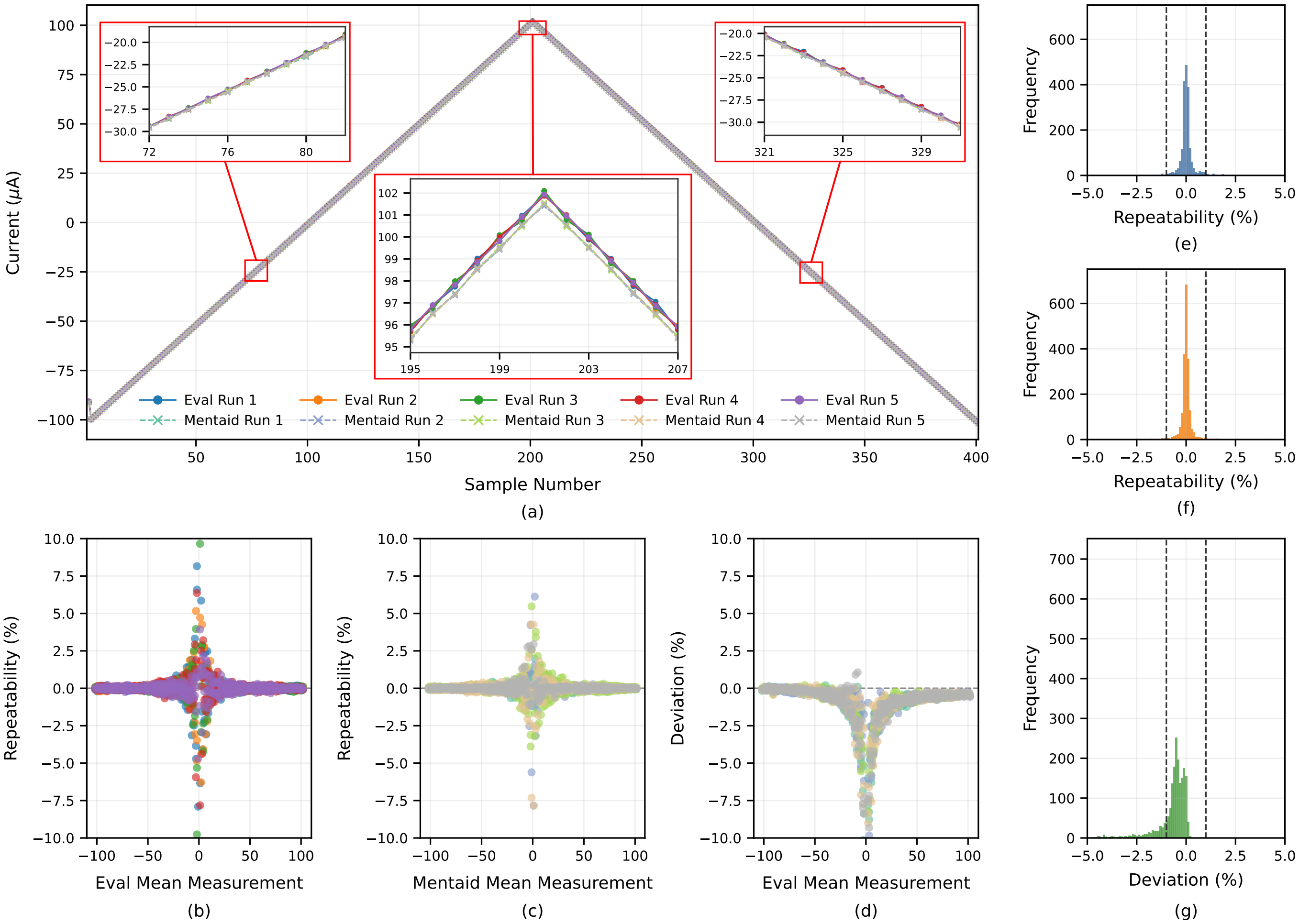


**Figure S18.** Cyclic voltammetry (CV) validation results for a 9.83 kΩ resistive load. (a) Time-series current response for five independent runs of both the Mentaid platform and the AD5941 evaluation board. (b) Pointwise repeatability distribution for the evaluation platform and (c) for the Mentaid platform. (d) Inter-platform deviation relative to the evaluation-board baseline. (e) and (f) Repeatability histograms for the evaluation platform and Mentaid platform, respectively. (g) Histogram of inter-platform deviation displayed over $\pm 5\,\%$; valid observations outside the display range remain included in the reported numerical statistics.

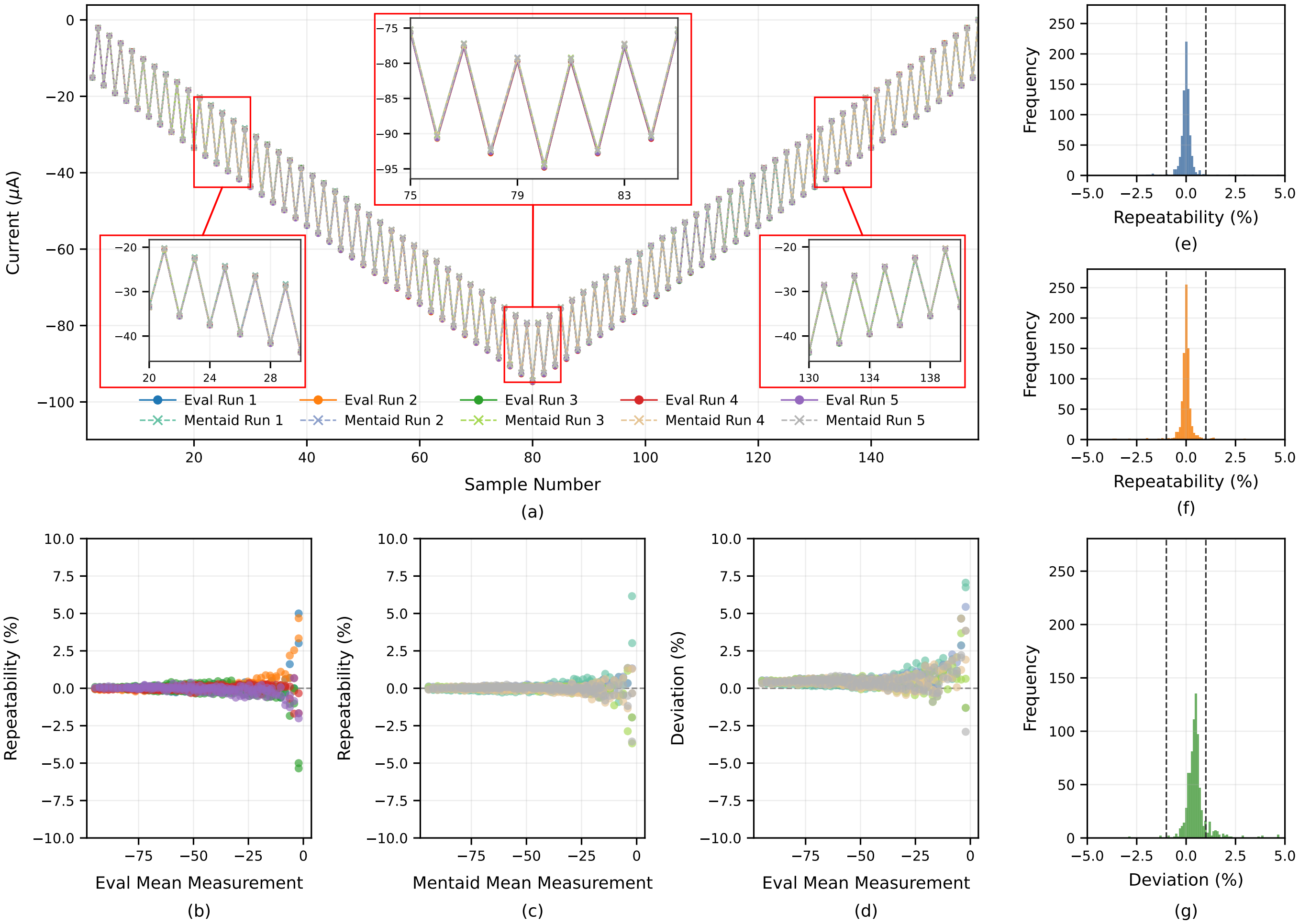


**Figure S19.** Square-wave voltammetry (SWV) validation results for a 9.83 kΩ resistive load. (a) Individually sampled current responses across the bidirectional SWV pulse sequence for five independent runs of both the Mentaid platform and the AD5941 evaluation board. (b) Pointwise repeatability distribution for the evaluation platform and (c) for the Mentaid platform. (d) Inter-platform deviation relative to the evaluation-board baseline. (e) and (f) Repeatability histograms for the evaluation platform and Mentaid platform, respectively. (g) Histogram of inter-platform deviation displayed over $\pm 5\,\%$; valid observations outside the display range remain included in the reported numerical statistics.

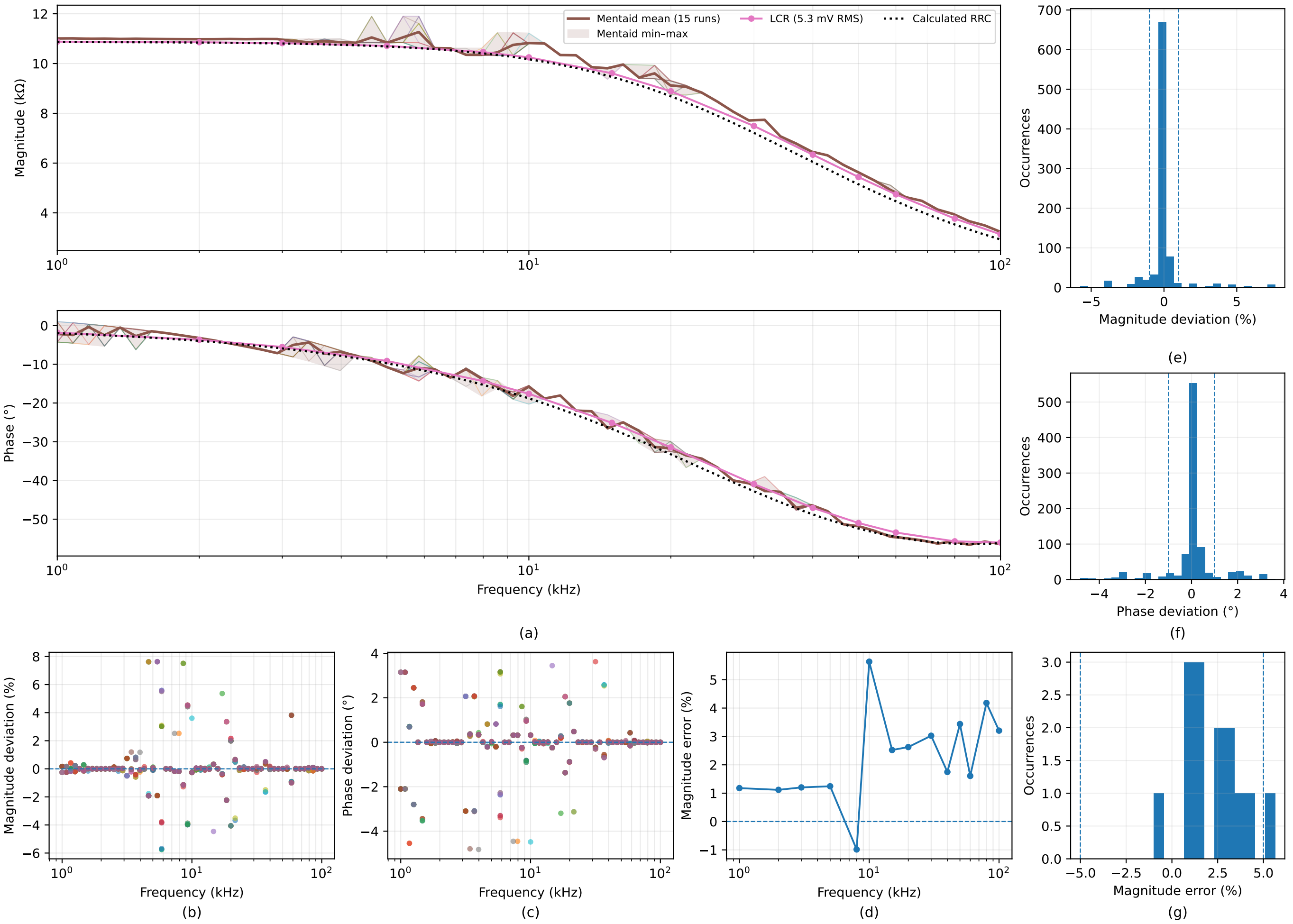


**Figure S20.** LCR-referenced electrochemical impedance spectroscopy (EIS) characterization of Mentaid v2 using an $R_2 + (R_1 \parallel C_1)$ test network. (a) Impedance magnitude and phase from 15 Mentaid sweeps (61 logarithmically spaced frequencies, 1 kHz to 100 kHz), the Keysight E4980AL reference (14 measured frequencies at 5.3 mV RMS), and the analytical RRC response calculated from individually measured component values; shading shows the Mentaid run-to-run minimum–maximum range. (b) Signed magnitude deviation of individual Mentaid readings from their frequency-specific 15-run mean, expressed as a percentage. (c) Signed phase deviation from the corresponding Mentaid mean phase, expressed in degrees. (d) Signed relative Mentaid magnitude error with respect to the LCR reference at its 14 measured frequencies. For this comparison, Mentaid real and imaginary impedance components were interpolated separately in logarithmic frequency for each run before calculating magnitude and averaging across runs. (e) and (f) Distributions of the 915 signed magnitude and phase deviations, respectively. (g) Distribution of the 14 signed LCR-referenced magnitude errors. Dashed histogram reference bounds are visual guides and do not represent instrument specifications; all recorded observations are retained in the statistical analysis.

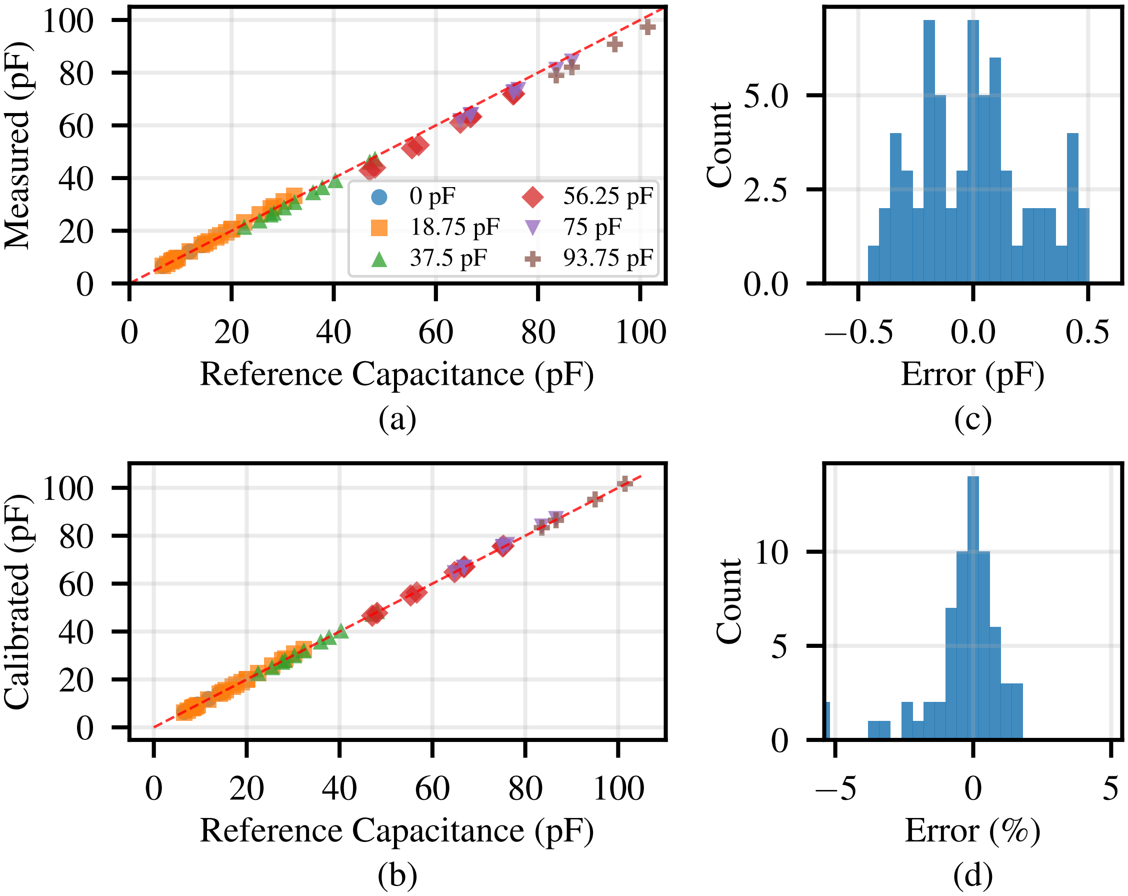


**Figure S21.** FDC1004 capacitive sensing characterization at six programmed CAPDAC offsets using 64 readings across 39 reference capacitances (6.54 pF–101.48 pF). (a) Uncorrected readings versus reference capacitance, coloured by CAPDAC setting. (b) Readings after per-setting mean-error correction computed from the same measurements; dashed lines in (a) and (b) indicate the ideal unity response. (c) Distribution of offset-corrected signed errors in pF. (d) Distribution of the corresponding signed percentage errors relative to the reference capacitance; two observations below −5 % are included in the left underflow bin. The plotted correction and residual-error statistics are in-sample rather than an independent calibration validation.

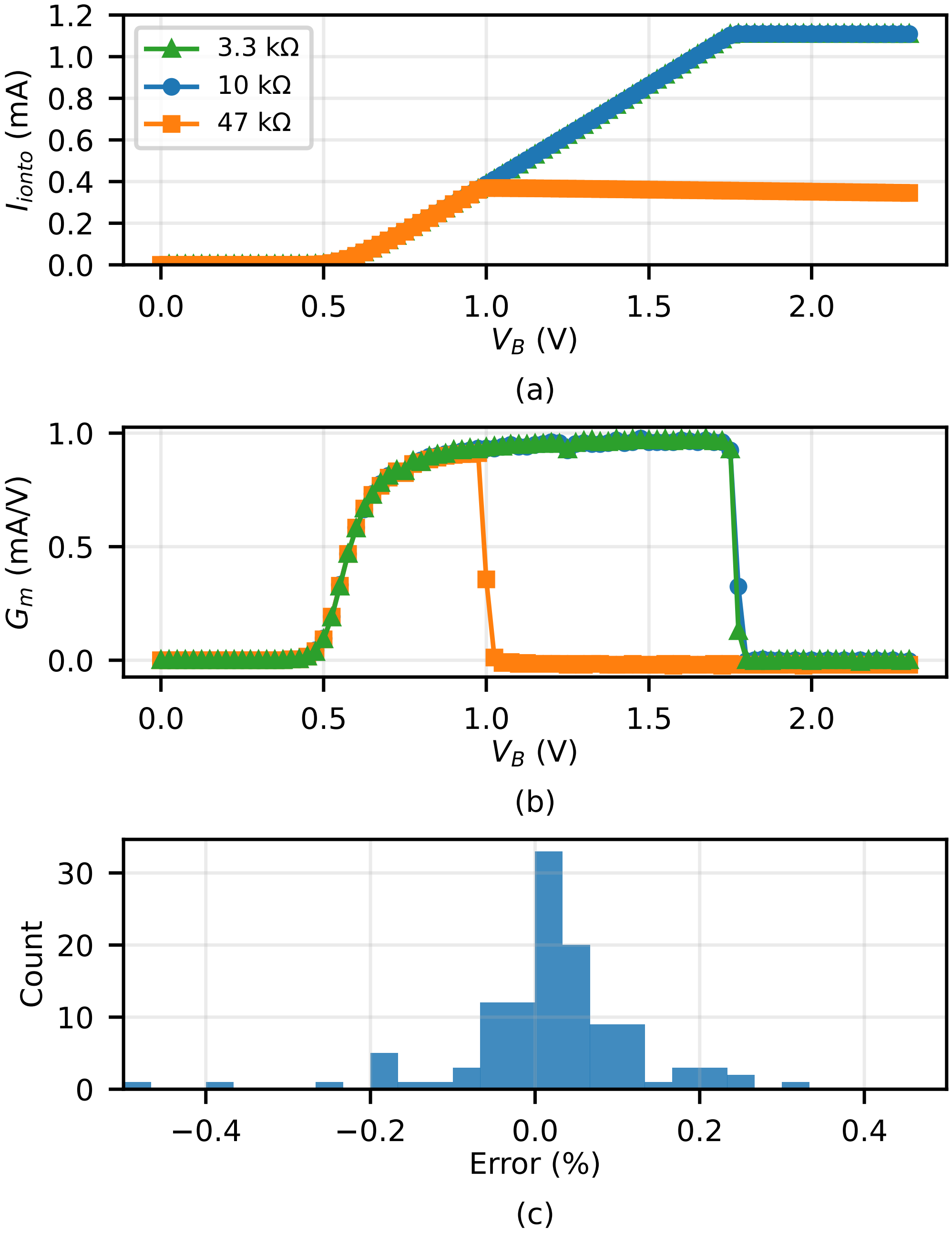



**Figure S22.** Iontophoresis current-driver characterization using 3.3 kΩ, 10 kΩ, and 47 kΩ resistive loads. (a) Externally measured delivered current versus programmed base-bias voltage $V_B$, showing load-dependent current plateaus. (b) Incremental transconductance obtained from the measured current and bias steps, illustrating the active-control region and roll-off as current plateaus. (c) Relative deviation of on-board current telemetry from the external reference over the selected bias interval $0.625\,\mathrm{V} \leq V_B \leq 1.625\,\mathrm{V}$ (41 observations per load; 123 total). The histogram displays ±0.5 %; five selected observations lie outside these displayed limits.

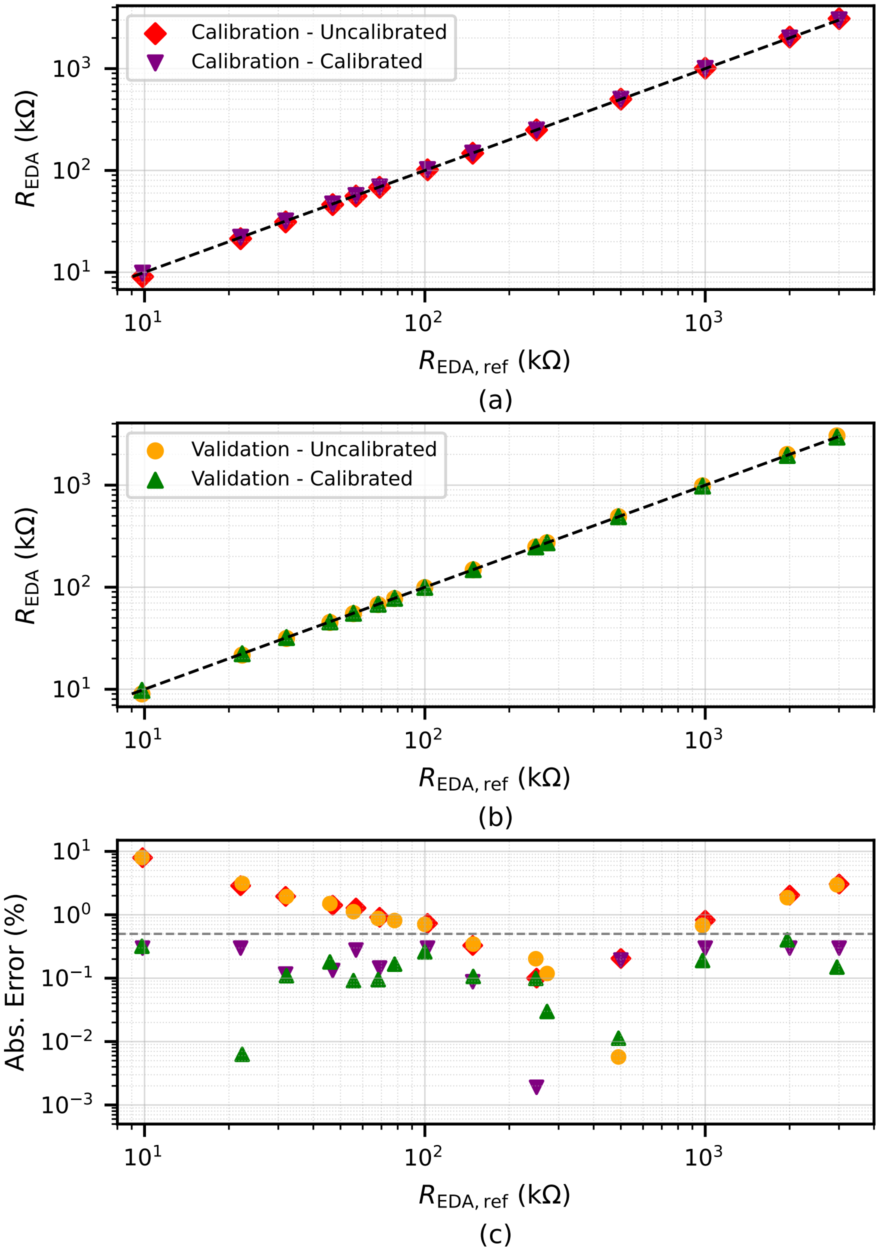


**Figure S23.** EDA resistance–reconstruction characterization with discrete loads spanning approximately 10 kΩ to 3 MΩ. (a) Reference resistance compared with the uncorrected and fourth–order–polynomial–corrected response for 13 calibration setpoints obtained from 19 load measurements. (b) Application of the same correction, without refitting, to 15 independent validation loads. (c) Absolute relative resistance error before and after correction for both datasets, shown on a logarithmic scale; the dashed horizontal line marks the 0.5 % target. All plotted calibrated measurements are below that threshold.

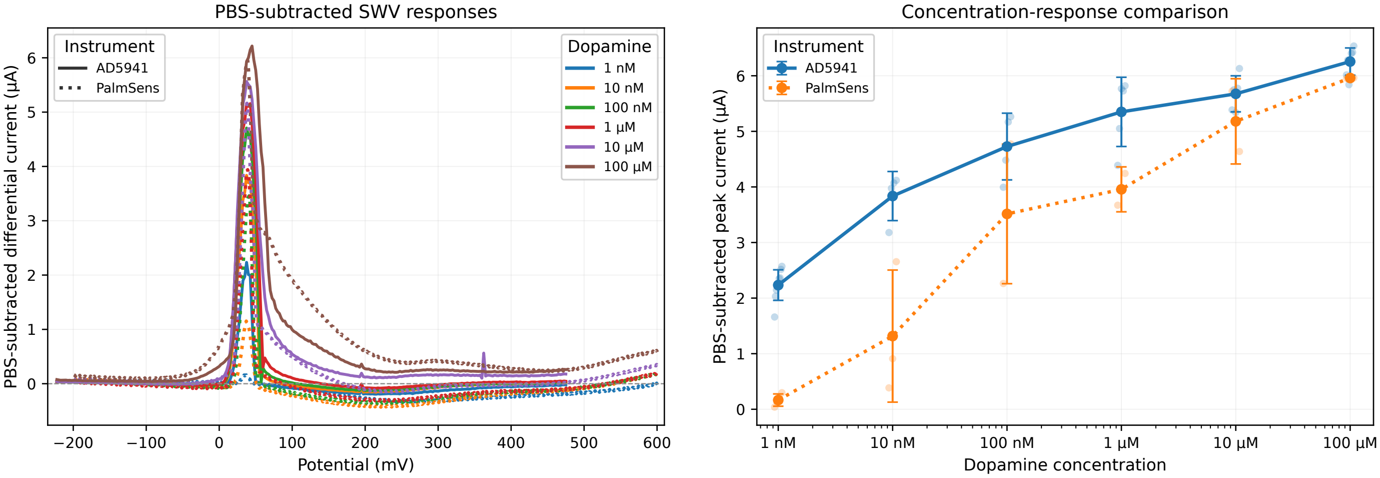


**(a)** **(b)**

**Figure S24.** Laboratory dopamine sensing validation (1 nM – 100 $\mu$M). (a) PBS-subtracted SWV mean responses measured by Mentaid v2 and PalmSens. The Mentaid potential axis was shifted by $-22.5$ mV, corresponding to the 20 mV SWV amplitude plus one 2.5 mV potential step; measured currents were unchanged. (b) PBS-subtracted peak currents versus concentration, showing mean $\pm$ sample standard deviation and individual measurements. PBS subtraction was performed separately for each instrument.

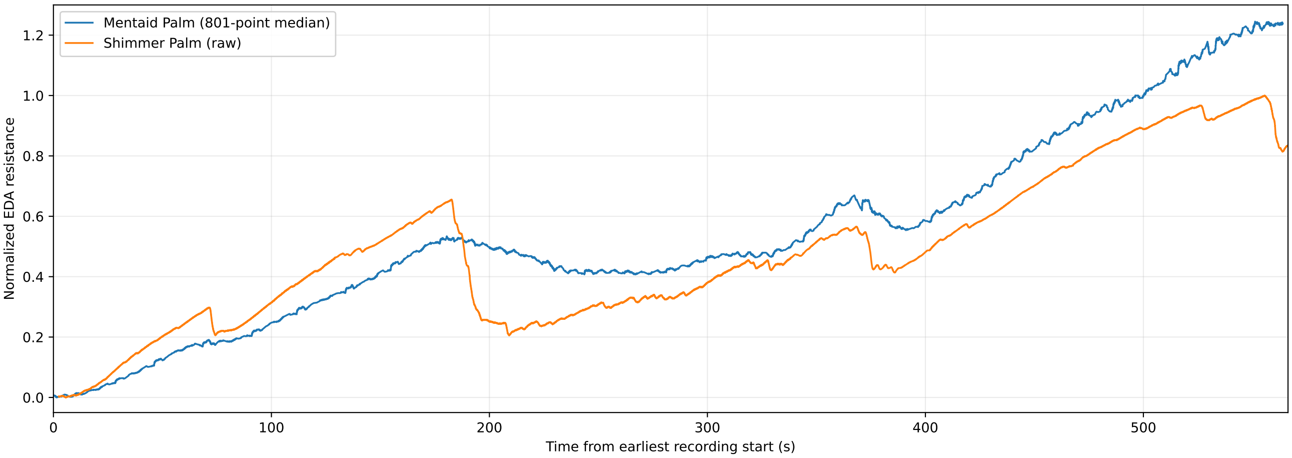


**(a)**

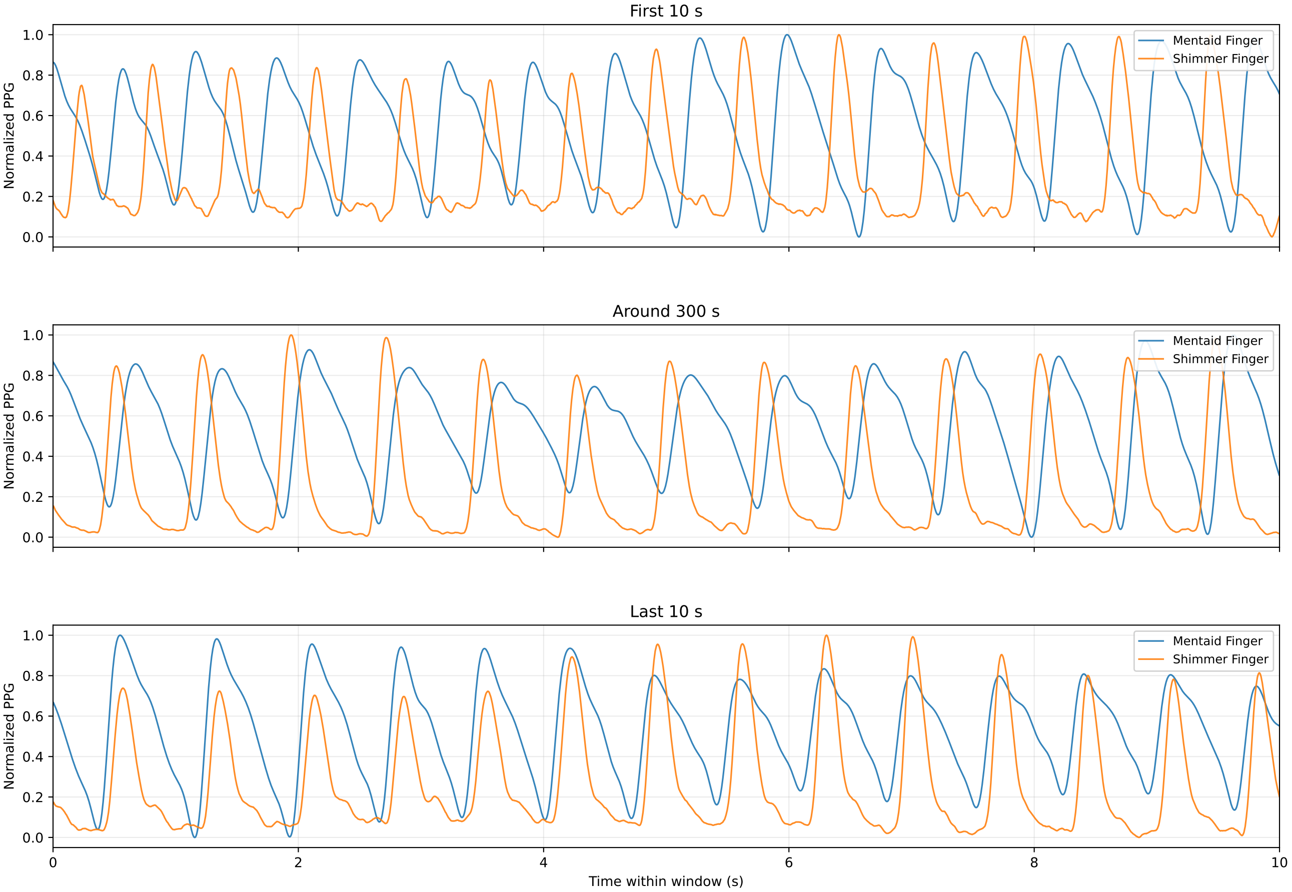


**(b)**

**Figure S25.** Single-participant CPT feasibility comparison between Mentaid v2 and Shimmer. (a) Normalized palm EDA resistance over the full recording. (b) Normalized finger PPG during three 10 s intervals (beginning, approximately 300 s, and end). Mentaid PPG polarity was inverted for visualization. No manual inter-device temporal alignment was applied.

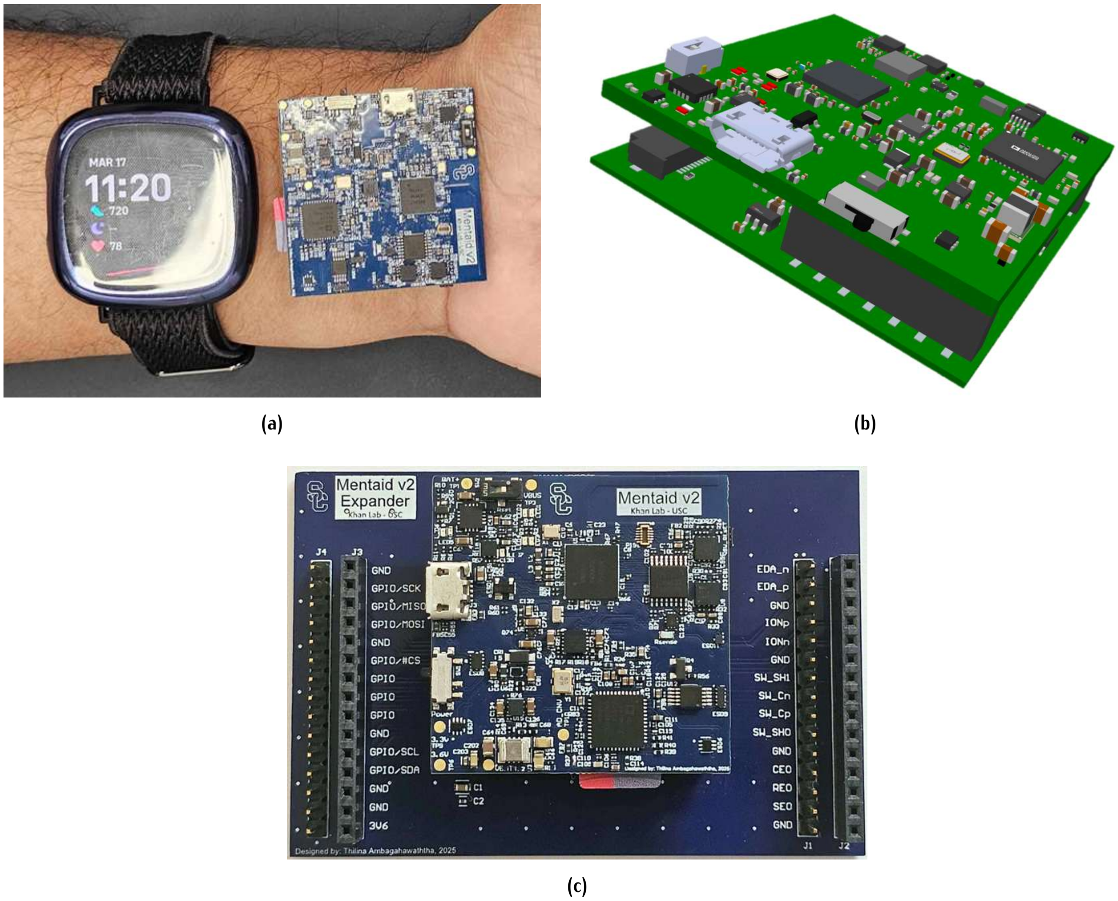



**Figure S26.** Photographs and assembly render of the hardware. (a) Assembled board on the wrist beside a smartwatch. (b) Rendered assembly of the backplane and a sensor card from the design files. On the body the sensor card is the layer that faces the skin, under the board, as in main-text Fig. 1a. (c) Breakout card that exposes all header signals for prototyping.

### Supplementary Listing 1

Firmware-provided JSON schema describing an EDA stream and the corresponding control operation.

```json
[
    { "id": "rEDA", "name": "EDA", "rate": "1 Hz" },

    {
        "id": "EDA_CTRL",
        "name": "EDA (Control)",
        "rate": "1 Hz",
        "meta": {
            "kind": "control",
            "controlview": {
                "controls": [
                    {
                        "Label": "EDA",
                        "name": "EDA",
                        "value": 0,
                        "value_prefix": "__",
                        "step": 0,
                        "step_prefix": "__",
                        "control_type": "toggle_only",
                        "ctl": { "op": "SET_EDA", "ack": true }
                    }
                ],
                "view": [
                    { "Label": "rEDA", "name": "rEDA", "group": 0 }
                ]
            }
        }
    }
]
```
